# Targeted Tat mRNA delivery transactivates HIV-1 and SHIV expression *in vivo* despite suppressive therapy

**DOI:** 10.64898/2026.12.05.771591

**Authors:** Edward F. Kreider, Vincent H. Wu, Francesco P. Pennino, Hongil Kim, Amie Albertus, Jayme Nordin, Jonathan Richard, Khumoekae Richard, Federica Severi, Rajesvaran Ramalingam, Molly M. H. Sung, Cindy Bowman, Suvadip Mallick, Li Zhu, Sri Lakshmi T. Boodapati, Muhammad Shawkat Alam, Justin Su, Obinna Uzosike, Marziyeh Hajilyani, Vladimir V. Shuvaev, Matthew Fair, Emery Register, Paridhima Sharma, Tyler H. L. Yang, Tyler Papp, Houping Ni, Hamideh Parhiz, Andrew Kossenkov, Pablo Tebas, Karam Mounzer, Katharine J. Bar, Ian Tietjen, Pradeep D. Uchil, Wilton B. Williams, Barton F. Haynes, Jeffrey Lifson, Andrés Finzi, Paulo J. C. Lin, Ying K. Tam, Michael R. Betts, Luis J. Montaner, Guido Ferrari, Priti Kumar, Daniel T. Claiborne, Drew Weissman

## Abstract

Persistent viral reservoirs remain a barrier to an HIV cure in part due to their low viral gene expression, which facilitates evasion from host- and intervention-mediated clearance of infected cells. Prior efforts to drive viral gene expression under suppressive antiretroviral therapy have yielded inadequate potency or dose-limiting toxicity. Here, we describe anti-CD4-targeted Tat mRNA-lipid nanoparticles, which selectively reverse latency in cell lines and primary human cells. Further, we show that they reproducibly transactivate viral transcription following intravenous infusion in humanized mice and nonhuman primates, inducing viral transcription and viral load blips during antiretroviral therapy. These data demonstrate a rationally designed targeted mRNA gene therapy can precisely reactivate lentivirus expression both *in vitro* and *in vivo*.

---

Lifelong persistence of a largely quiescent but reactivatable viral reservoir poses a major barrier to an HIV cure (*1*). As such, the field has sought out approaches that can potently reactivate translation of viral proteins and thereby enable recognition and clearance of reservoir cells (*2*). Despite their theoretical promise, many of these latency reversing agents (LRAs) that activate or inhibit host proteins (*e.g.*, histone deacetylase inhibitors) have had limited success due to off-target activity, toxicity, and inadequate potency (*2*, *3*). More recent efforts have focused on countering virus-specific blocks to latency reversal, such as delivery of the viral transactivator Tat. In the absence of sufficient Tat, HIV-1 transcription aborts after 60 nucleotides. When Tat is present, it binds that 60-nucleotide transactivation response (TAR) element and induces efficient elongation (*4*, *5*). Notably, abortive TAR transcripts can be found in 89-100% of infected peripheral CD4^+^ T cells from individuals on combination antiretroviral therapy (cART) (*6*). These data, plus decades of investigation and mathematical modeling (*7*, *8*), suggest that insufficient Tat expression remains a major block to latency reversal, and thus provides a rationale for delivering Tat as a strategy to reactivate quiescent proviruses. Unfortunately, wildtype Tat is cytotoxic (*9–11*) and cells that harbor proviruses resist nucleic acid uptake *in vivo*, posing a barrier to therapeutic delivery (*12*).

Here, we describe a tailored mRNA intervention designed to specifically and potently reactivate HIV-1 through targeted delivery of nucleoside-modified mRNA encoding Tat. In contrast to other reported mRNA-based approaches (*13–15*), this strategy uses an anti-CD4-targeted lipid nanoparticle (LNP) platform to deliver mRNA encoding a full-length engineered Tat variant with reduced cytotoxicity (*10*). We evaluated this approach in cell line models of latency, primary cells from people with HIV (PWH), HIV-1-infected humanized mice, and simian/human immunodeficiency virus (SHIV)-infected nonhuman primates. These studies establish the feasibility of safely and transiently inducing Tat expression *in vivo*, provide a platform for mechanistic investigation of viral persistence and latency, and support its further development for inclusion in HIV cure strategies.

## Tat mRNA Design and Validation

Tat exhibits length polymorphism and considerable sequence diversity among primary HIV-1 isolates, posing an issue for mRNA design. We generated nucleoside-modified mRNAs encoding the wildtype HIV-1_JRCSF_ Tat (Tat.JRCSF) or Tat.R5M4 variant harboring alanine substitutions that attenuate cytotoxicity (*10*). Both are distinct from previously described exon-1 mRNA-encoded Tat variants (**Fig. 1A**) (*13–16*). Following transfection into the TZM-bl reporter cells, in which *beta-galactosidase* and *luciferase* expression is controlled by the HIV-1 promoter, both Tat mRNAs induced robust reporter activity (**Fig. 1B**, **S1A**). Luciferase expression persisted for 3 days, consistent with Tat-driven amplification of HIV-1 transcription (**Fig. 1C**).

**Figure 1:**
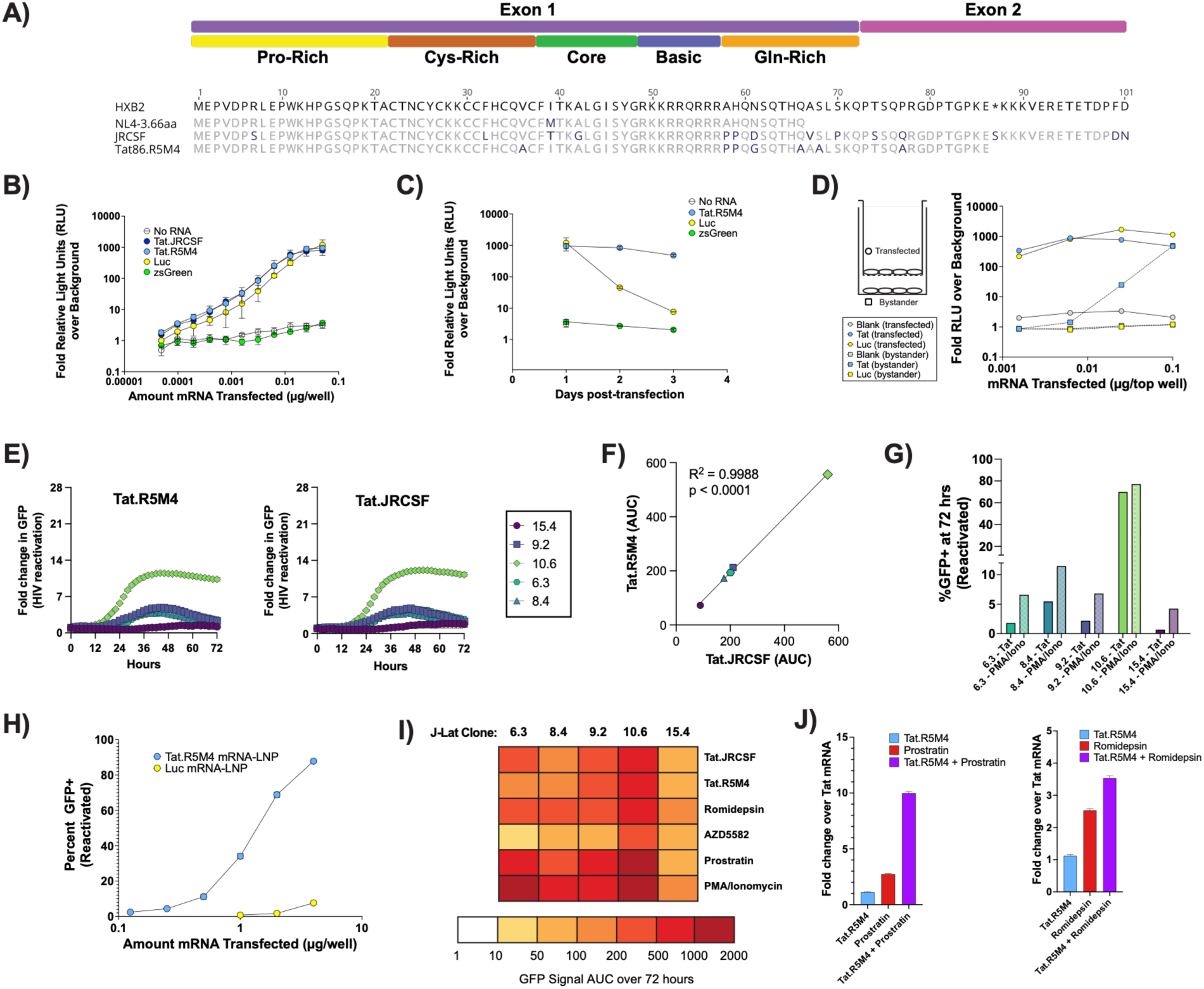
Tat mRNA potently transactivates HIV-1 expression *in vitro*. **A)** Amino acid alignment of Tat variants relative to HIV-1_HXB2_. Functional domains are indicated. **B)** HIV-1 promoter transactivation following transfection of TZM-bl reporter cells with the indicated mRNAs. Luciferase activity is shown as fold change over non-transfected controls. **C)** Persistence of Tat-mediated transactivation in TZM-bl cells depicted as fold change of luciferase signal over non-transfected controls for 3 days post transfection. **D)** Assessment of HIV transactivation in directly transfected cells (circles) and non-transfected bystander cells (squares) using a transwell system in which only cells in the upper chamber were transfected (left). Cells were transfected with Tat mRNA (blue), luciferase mRNA (yellow), or no mRNA (grey; non-transfected). **E)** Live cell imaging of J-Lat clones following treatment with either Tat.R5M4 or Tat.JRCSF plotted as fold GFP signal above baseline. **F)** Correlation of area under the curve analysis of cumulative reactivation from panel **E**. **G)** Percent GFP^+^ cells at 72 hours following treatment with Tat mRNA-LNP (solid) or PMA/Ionomycin (patterned). **H)** Percent GFP^+^ (reactivated) J-Lat 10.6 cells 72 hours following treatment with a range of doses of Tat (blue) or luc (yellow) mRNA-LNP. **I)** AUC analysis of longitudinal live cell imaging of GFP signal in five J-Lat clones treated with the indicated latency reversing agents. **J)** Increased fold reactivation of J-Lat 6.3 following combined treatment with Ib-Tat mRNA-LNP with either prostratin (left) or romidepsin (right).

Because Tat protein can penetrate membranes (*17*, *18*), we next evaluated whether mRNA-encoded Tat could transfer between cells. Using a transwell system, we found that transfection of TZM-bl cells on one side of a semipermeable membrane induced reporter signal in physically separated, untransfected cells (**Fig. 1D**). In contrast, transfection of luciferase mRNA only generated signal in transfected cells. Mutation of the Tat polybasic region abolished transactivation function (**Fig. S1B**). These findings demonstrate that mRNA-encoded Tat retains its membrane permeating activity, a feature that could extend its activity beyond directly targeted cells and potentially enhance *in vivo* efficacy.

We next evaluated whether Tat mRNA could reactivate HIV-1 expression in the J-Lat cell line models of latency. Both Tat.JRCSF and Tat.R5M4 mRNA-LNP induced a range of reactivation as measured with live-cell fluorescence imaging, with greatest signal seen in J-Lat 10.6 (**Fig. 1E**). Consistent with their equivalent potency in transactivating HIV-1 expression, we observed excellent concordance between area under the curve (AUC) measurements of GFP intensity for both variants (**Fig. 1F).** Moreover, flow cytometric analysis at 72 hours following mRNA-LNP treatment confirmed these findings, again with the greatest reactivation seen among J-Lat 10.6 cells (**Fig. 1G**). The degree of J-Lat 10.6 reactivation was mRNA dose-dependent, whereas sham mRNA-LNP yielded little signal (**Fig. 1H, S1C**). The kinetics and magnitude of reactivation differed from those of other LRAs, with Tat mRNA showing a modest delay in onset **(Fig. 1I, S1D).** Overall, Tat mRNA demonstrated a breadth of activity comparable to romidepsin and prostratin in J-Lat clones, with potency similar to romidepsin but lower than prostratin (**Fig. S1D**).

Because insufficient Tat expression likely represents only one barrier to HIV-1 reactivation, we combined Tat mRNA with other LRAs. J-Lat clone 6.3 showed limited reactivation with multiple single LRAs **(Fig. 1, S1D)**, providing a stringent model to test combinatorial activity. Co-administration of Tat mRNA with either prostratin or romidepsin enhanced reactivation beyond that observed with either agent alone **(Fig. 1J, Fig. S2A-J)**. Similar effects were observed across multiple J-Lat clones **(Fig. S2K-L)**. Thus, delivery of Tat mRNA overcomes a major barrier to latency reversal and can be combined with small molecule LRAs to demonstrate potentiated activity.

## Tat mRNA Delivery to Primary Cells

As conventional mRNA-LNP delivery to primary T cells is inefficient *in vivo*, we previously developed anti-CD4-targeted LNP for mRNA delivery to murine lymphocytes (*12*). Here, we adapted that approach for use in humans and nonhuman primates by conjugating the FDA-approved antibody ibalizumab to the LNP surface (Ib-mRNA-LNP; **Fig. 2A**) (*19*, *20*). Compared with non-targeted mRNA-LNP, Ib-eGFP mRNA-LNP delivered mRNA to nearly 100% of CD4^+^ T cells **(Fig. 2B)**. In PBMCs from fourteen donors, Ib-ZsGreen mRNA-LNP was highly specific for mRNA delivery to CD4^+^ immune cells **(Fig. 2C)**. Monocyte transfection efficiency varied among donors **(Fig. 2C)** and roughly correlated with CD4 expression **(Fig. S3A)**. PBMCs treated with Ib-Tat mRNA-LNP showed minimal loss of viability as measured by Annexin V/Live-Dead staining (**Fig. S3B**), and toxicity was substantially lower when compared to treatment with romidepsin or PMA/Ionomycin **(Fig. S3C)**. Moreover, no differences in toxicity were observed between Ib-Tat mRNA-LNP and Ib-ZsGreen mRNA-LNP (**Fig. S3D**).

**Figure 2:**
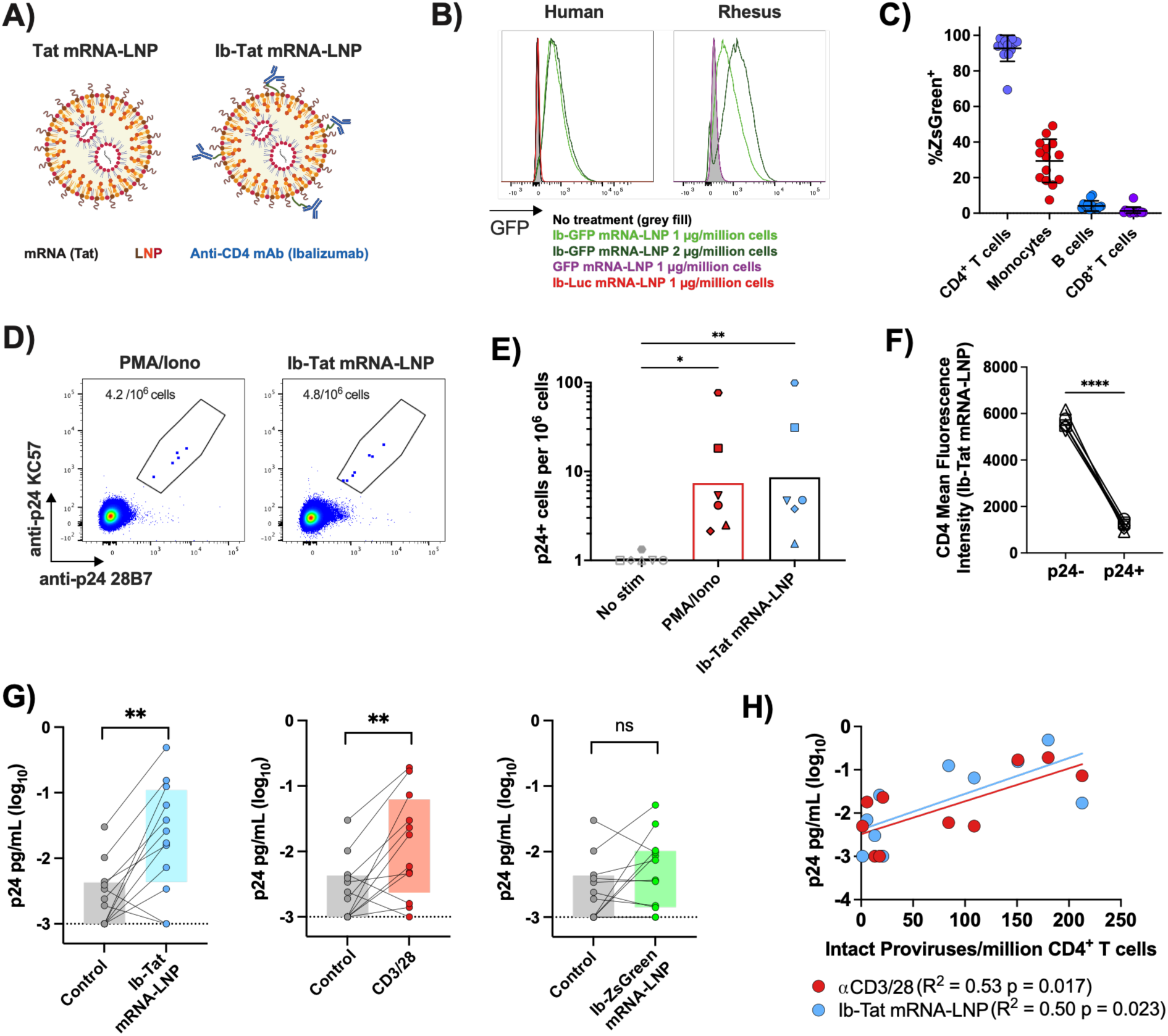
Ib-Tat mRNA-LNP reactivates HIV-1 expression in primary latency models *ex-vivo*. **A)** Schematic of unconjugated mRNA-LNP (left) and Ibalizumab-targeted mRNA-LNP (right). **B)** GFP expression in primary human and rhesus CD4^+^ T cells 72 hours following treatment with Ib-GFP mRNA-LNP. Histogram overlays are colored according to the treatment condition indicated in the key. **C)** Percent ZsGreen^+^ cells among leukocyte subsets 72 hours following treatment of PBMCs with Ib-ZsGreen mRNA-LNP (n=14 PBMC donors). **D)** Representative flow cytometry panels depicting intracellular p24 expression following treatment of CD4 T cells from cART-suppressed PWH with PMA/Ionomycin or Ib-Tat mRNA-LNP. **E)** Quantification of p24^++^ cells detected following treatment with PMA/Ionomycin or Ib-Tat mRNA-LNP across six PWH. Statistical significance was calculated using Freidman’s test. **F)** Surface CD4 MFI on p24^+^ and p24^-^ cells from the samples shown in **E** with significance determined using a paired student’s t test. **G)** PBMCs from twelve cART-suppressed PWH were left untreated (grey), treated with Ib-Tat mRNA-LNP (blue), stimulated with anti-CD3/CD28 beads (red), or treated with Ib-ZsGreen mRNA-LNP (green). Supernatants were harvested 72 hours later and HIV p24 levels were quantified using ultrasensitive SIMOA ELISA. Statistics generated from Wilcoxon matched-pairs signed ranked test. **H)** Linear regression comparing intact provirus frequencies measured by IPDA to p24 levels following stimulation with anti-CD3/CD28 beads (red) or Ib-Tat mRNA-LNP (blue). Each symbol represents an independent donor. For all panels *p<0.05, **p<0.01, ****p<0.0001.

With an efficient vehicle for delivery of mRNA to CD4^+^ cells established, we next interrogated whether Tat mRNA could induce HIV-1 expression in cells from PWH on cART. We quantified intracellular p24 expression and p24 release following Tat mRNA delivery. CD4^+^ T cells from six PWH were treated with either PMA/Ionomycin or Ib-Tat mRNA-LNP and analyzed 72 hours later. Following treatment with Ib-Tat mRNA-LNP, we observed 1-10 p24^+^ cells per million, consistent with reported frequencies of the inducible reservoir (**Fig. 2D-E**) (*21*). The rate of reactivation was comparable to mitogen stimulation, consistent with other studies (*13*). Further, reactivation was accompanied by CD4 downregulation (**Fig. 2F**). In complementary assessments of reactivation, supernatants from PBMCs treated with anti-CD3/CD28 antibodies, Ib-Tat mRNA-LNP, or Ib-ZsGreen mRNA-LNP were sampled and assessed for p24 at 72 hours. Treatment with Ib-Tat mRNA-LNP induced p24 release comparable to that observed upon anti-CD3/CD28 stimulation (**Fig. 2G**). Notably, the magnitude of p24 production following reactivation with either anti-CD3/CD28 or Tat-mRNA correlated with the size of the intact reservoir **(Fig. 2H)**. Together, these findings demonstrate that targeted Ib-Tat mRNA-LNP can reactivate HIV-1 protein expression in primary T cells *ex vivo*.

## Multiomic and Single Cell Analysis

Next, we investigated the impact of Tat.R5M4 expression on the transcriptome and chromatin accessibility in J-Lat 10.6 cells. 18-72 hours following treatment with Tat or Luc mRNA-LNP, we performed single-cell multiomic profiling to simultaneously assess both the chromatin accessibility via single cell assay for transposase-accessible chromatin (scATACseq) and transcriptome (scRNAseq). Cells treated with Luc or Tat mRNA-LNP occupied similar high dimensional space, indicating similar multiomic profiles (**Fig. 3A**). In contrast, cells treated with PMA/ionomycin formed a distinct cluster, consistent with the pleiotropic effects of mitogen stimulation (**Fig. 3A**).

**Figure 3:**
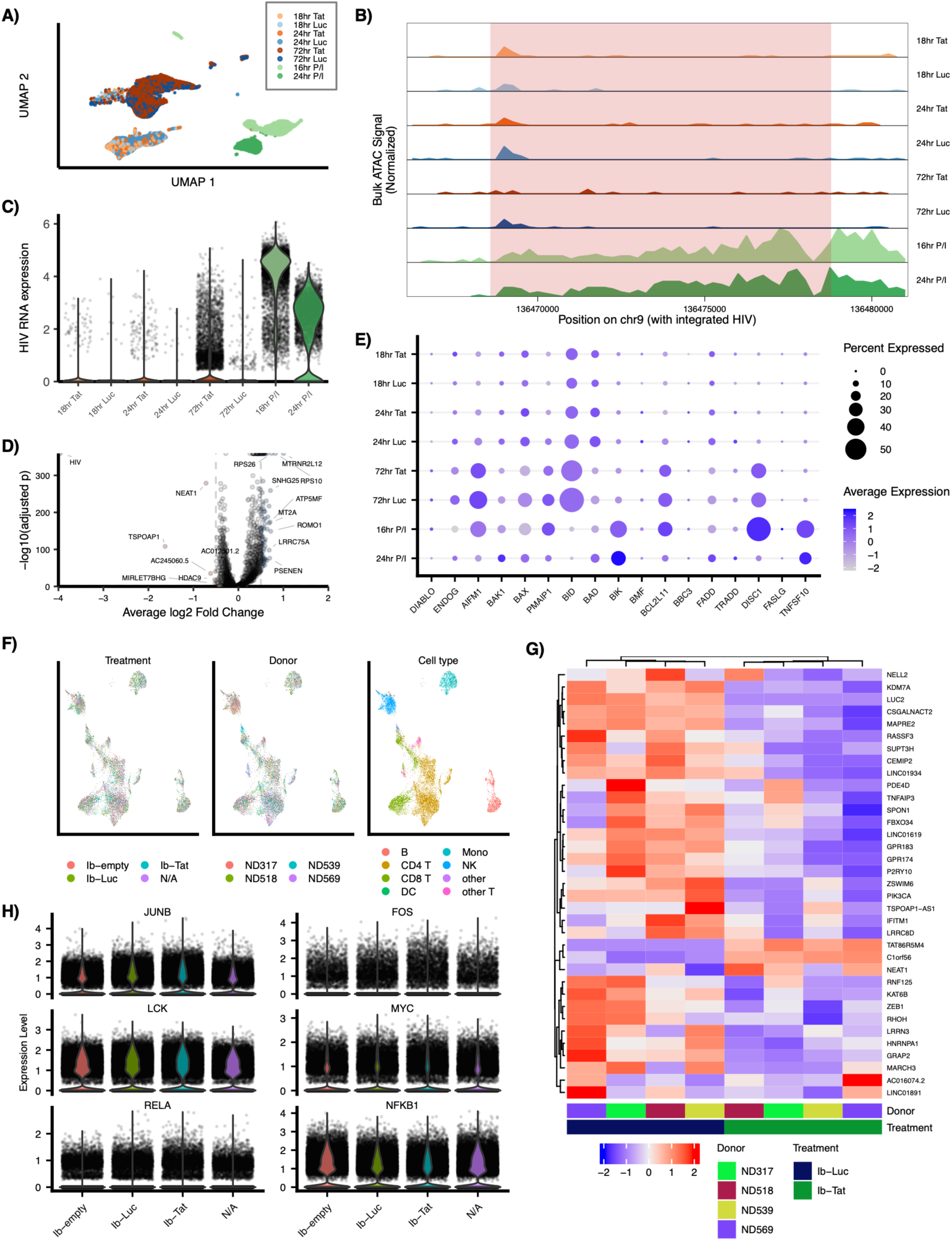
Tat mRNA selectively induces HIV-1 transcription with minimal perturbation of host transcription. **A)** UMAP visualization of integrated multiomic data sets colored by treatment condition and timepoint. **B)** Chromatin accessibility across the integrated proviral locus in J-Lat 10.6 measured by ATACseq. Genomic coordinates are indicated on the X-axis. Color coding is as in **A**. **C)** HIV RNA expression measured by single-cell RNA sequencing across treatment conditions and timepoints. **D)** Volcano plot of differentially expressed host transcripts comparing Tat mRNA-LNP- and Luciferase mRNA-LNP-treated cells. Differential expression is shown as average log_2_-fold change versus adjusted *P* value. **E)** Bubble plot showing expression of apoptosis-associated genes across treatment conditions and timepoints shown in **A-D**. Dot size indicates percent of cells expressing the indicated transcript and color intensity reflects average expression level. **F)** UMAP projections of scRNAseq data from PBMCs derived from 4 participants. Cells are colored by treatment condition, donor source, or annotated cell type. N/A indicates untreated cells. **G)** Heatmap of differentially expressed host transcripts identified following comparison of Ib-Tat mRNA-LNP- and Ib-Luc mRNA-LNP-treated cells across donors. **H)** Expression levels of representative T cell activation-associated transcripts stratified by treatment condition.

Assessment of chromatin accessibility across the proviral locus revealed minimal changes following Tat mRNA-LNP treatment. In both Luc and Tat mRNA-LNP-treated cells, accessibility remained restricted to the viral long terminal repeat, whereas PMA/ionomycin-treatment resulted in chromatin accessibility throughout the provirus (**Fig. 3B**). Despite minimal measured change to proviral chromatin, Tat mRNA-LNP induced HIV-1 transcription (**Fig. 3C**). HIV-1 RNA levels following Tat mRNA-LNP treatment remained lower than those observed following PMA/Ionomycin, indicating that Tat can promote viral transcriptional activation without extensive chromatin remodeling.

We then performed differential gene expression analysis at 72 hours following Tat mRNA-LNP treatment. Only seven genes were significantly upregulated in Tat compared with Luc mRNA-LNP-treated cells (|average log2FC| > 0.5, adjusted p value < 0.05), with HIV-1 RNA by far the most enriched (**Fig. 3D**). A small number of ribosomal and mitochondrial genes were modestly elevated in Luc mRNA-LNP treated controls. Consistent with the favorable viability profile of Tat.R5M4, Tat mRNA-LNP treatment was not associated with pro-apoptotic gene expression relative to Luc mRNA-LNP controls, whereas PMA/ionomycin markedly increased transcripts associated with apoptosis, including *DISC1*, *TNFSF10*, and *BIK* (**Fig. 3E**).

We then extended our analysis to primary lymphocytes. Bulk RNAseq revealed few differentially expressed genes (DEGs) compared to untreated controls (**Fig. S4A**), while romidepsin induced >10,000 affected genes (**Fig. S4A,** FDR<5%). Transcriptional changes following Ib-Tat and Ib-ZsGreen mRNA-LNP treatment were highly correlated (**Fig. S4B**) and overlapping (**Fig. S4C**) suggesting that most changes reflected effects common to mRNA-LNP treatment rather than Tat expression. Only one gene, BZRAP1 (benzodiazepine receptor (peripheral) associated protein 1), was unique to Tat treatment (**Fig. S4D**). DEGs common to ZsGreen and Tat conditions nominated cellular pathways related to lipid signaling and biosynthesis (**Fig. S4E-F**).

To resolve potential cell type-specific effects, we performed single-cell RNA sequencing (scRNAseq) on PBMCs from four donors treated for 24 hours with Ib-Tat mRNA-LNP, Ib-Luc mRNA-LNP (sham mRNA), Ib-targeted empty LNP (vehicle), or nothing. After annotation, cells from each condition colocalized to a similar UMAP coordinate space and clustered predominantly by cell identity rather than treatment condition (**Fig. 3F**). Direct comparison of Ib-Tat and Ib-Luc mRNA-LNP treatment revealed 35 DEGs (|average log_2_FC| > 0.25 and adjusted p value < 0.05, **Fig. 3G**), with the largest differences in RNA abundance attributable to Tat and Luc transcripts themselves. Among endogenous genes, the most upregulated were *GPR174* (average log_2_FC of 0.42) after Ib-Luc mRNA-LNP treatment and *C1orf56* (average log_2_FC of 0.53) after Ib-Tat mRNA-LNP treatment, although these changes were modest. There was no difference in transcript abundance among genes associated with T cell activation (**Fig. 3H**). Consistent with the transcriptional analyses, multiparametric flow cytometry revealed no significant increase in CCR5, HLA-DR, CD69, CD25, or PD1 expression on CD4^+^ T cells after treatment with Ib-Tat mRNA-LNP across multiple donors **(Fig. S5A-B)** nor significant changes in frequency of markers associated with T cell memory phenotypes **(Fig. S5C-D)**. Together these data demonstrate that Ib-Tat mRNA-LNP delivered Tat.R5M4 can drive HIV-1 transcription with minimal perturbation of host cellular transcriptional and phenotypic programs.

## Transactivation in Humanized Mice

To evaluate activity *in vivo*, we evaluated Ib-mRNA-LNP delivery in humanized mice (hu-mice). Ib-Luc mRNA-LNP were administered intravenously at 10 µg (∼0.5 mg/kg) and mRNA expression was monitored longitudinally using bioluminescence imaging (**Fig. 4A-B**). Whole body imaging revealed robust luciferase signal that peaked 6-24 hours following infusion that predominantly localized to the liver and spleen (**Fig. 4B**). Consistent with CD4 receptor engagement and internalization during targeted mRNA delivery, surface CD4 staining on PBMCs was significantly reduced at 9 hours post-infusion compared to baseline (p < 0.001) and partially recovered by 144 hours (p < 0.01, **Fig. 4C, S7B**). In contrast, CD8 expression on CD8^+^ T cells remained unchanged (**Fig. 4C, S7B**). Reduced CD4 detection reflected receptor engagement or internalization rather than cell depletion as the frequencies of CD45⁺CD3⁺CD8^-^ and CD45⁺CD3⁺CD8⁺ T cell populations remained stable over time (**Fig. S7C**). Thus, Ib-targeted mRNA-LNP efficiently deliver to human CD4^+^ T cells in hu-mice.

**Figure 4:**
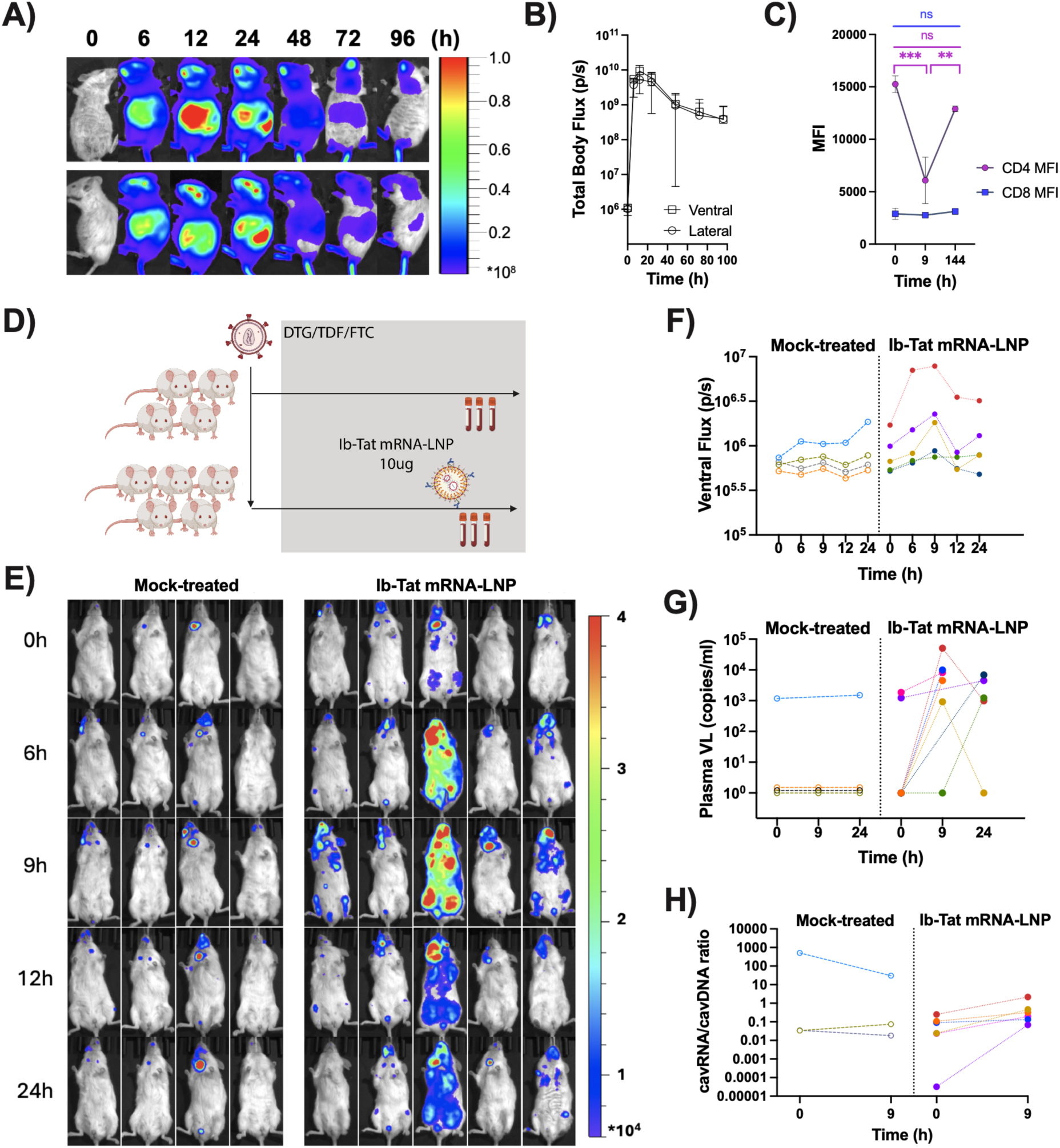
Ib-Tat mRNA-LNP induce HIV-1 transactivation in cART-suppressed hu-mice. **A)** Ventral and lateral bioluminescence imaging following intravenous administration of Ib-Luc mRNA-LNP. **B)** Quantification of whole-body bioluminescence signal from mice shown in A expressed as total flux (photons/s) over time. **C)** Surface expression of CD4 and CD8 on peripheral T cell subsets over 144 hours following Ib-Luc mRNA-LNP administration, shown as mean fluorescence intensity (MFI). Statistics calculated using a 2-way ANOVA comparison. **D)** Hu-mice were infected with HIV-1_CH040-nLuc_ and maintained on cART (dolutegravir, tenofovir, and emtricitabine). **E)** Longitudinal bioluminescence imaging of mock-treated (n=4) or Ib-Tat mRNA-LNP–treated (n=5) hu-mice at the indicated times post-administration. Vertical panels represent repeated longitudinal imaging of individual mice; horizontal panels represent different mice imaged at the same time point. **F)** Longitudinal quantification of nLuc signal in mice shown in E, expressed as whole-body ventral flux. Each line represents one mouse. **G)** Plasma viral load (PVL) measured by quantitative qRT^2^-PCR at indicated times post-administration of PBS (left) or Ib-Tat mRNA-LNP (right). Each line represents one mouse. **H)** Ratios of cell-associated RNA (cavRNA) to proviral DNA (cavDNA) measured by qRT^2^-PCR in PBMCs collected at the indicated time points. Each line represents one mouse. For all panels, *p < 0.05, **p < 0.01, ***p < 0.001, ****p < 0.0001. Scale bars in (A and E) denote radiance (photons/s/cm^2^/steradian).

We next evaluated whether Ib-Tat mRNA-LNP could induce HIV-1 transactivation *in vivo*. Hu-mice were infected with a nanoLuc luciferase (nLuc) reporter-expressing HIV-1 clone (HIV-1_CH040-nLuc_) and maintained on cART for 4 weeks (**Fig. 4D**). Eight of 11 animals (72%) achieved suppression of plasma viremia to below the assay limit of detection (300 copies/ml). Administration of Ib-Tat mRNA-LNP induced rapid expression of virally encoded reporter, with peak bioluminescence detected at 9 hours post-administration (**Fig. 4E-F**). Reporter induction was accompanied by increased on-cART viremia, ranging from 7 to >2500-fold compared to PBS-infused control hu-mice (**Fig. 4G)**. Ib-Tat mRNA-LNP treated hu-mice also showed increased ratios of cell-associated viral RNA (caRNA) to viral DNA (cavDNA), consistent with increased viral transcription (**Fig. 4H**). This increased caRNA:cavDNA ratio was most pronounced in splenic tissue 9 hours after treatment (p < 0.05, **Fig. S8C**).

Consistent with our prior observations, Ib-Tat mRNA-LNP was accompanied by reduced surface CD4 expression (p < 0.001) without altering CD8 expression or T cell frequencies (**Fig. S8A-B**). Reductions in CD4 staining were observed in cells isolated from multiple tissues (**Fig. S8D**). Infusion of control Ib-empty mRNA-LNP lacking mRNA did not induce reporter signal or plasma viremia (**Fig. S9**), demonstrating that reactivation required Tat mRNA delivery. Together, these findings demonstrate rapid induction of HIV-1 transcription by Ib-Tat mRNA-LNP during suppressive cART in humanized mice.

## Transactivation in Rhesus Macaques

Finally, we evaluated *in vivo* transactivation in a rhesus macaque model. Nine Indian origin rhesus macaques (RM) were challenged with SHIV.BG505 and placed on cART ∼38 weeks later (**Fig. 5A**). Animals exhibited a range of setpoint viral loads that suppressed upon initiation of cART (**Fig. 5B**). Animals were separated into three groups (N=3 per group): vehicle control, 0.3 mg/kg Ib-Tat mRNA-LNP, and 1.0 mg/kg Ib-Tat mRNA-LNP (**Fig. 5A, Table S1**). Control animals underwent sampling both without infusion and upon receipt of vehicle control at timepoints matching the low and high dose groups, respectively.

**Figure 5:**
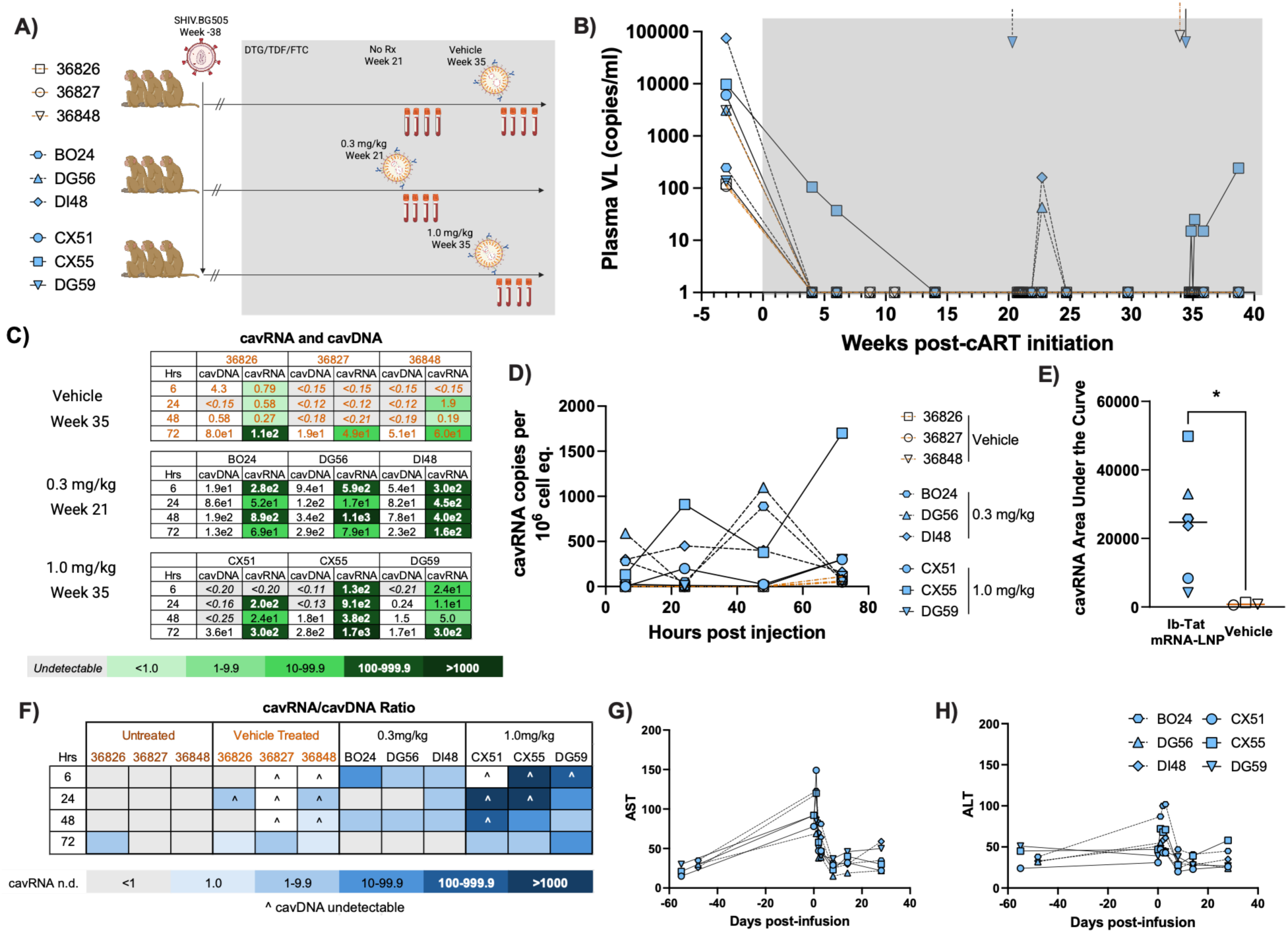
Ib-Tat mRNA-LNP induce transactivation in cART-suppressed macaques. **A)** Study design and figure legend for subsequent panels. Untreated/vehicle-treated NHPs are indicated with open symbols and brown lines/font, whereas low dose (dotted line) and high dose (solid line) Ib-Tat mRNA-LNP-treated macaques are shown in blue symbols. **B)** SIV viral load copies in plasma. Grey area indicates period of cART treatment and symbols correspond to those in **A**. Arrows indicate the timing of infusions of Ib-Tat mRNA-LNP (blue fill) or Ib-empty LNP (brown line, empty arrowhead). **C)** Raw cavRNA (SIV RNA copies per million cell equivalents) and cavDNA (SIV DNA copies per million cell equivalents) values depicted, with cavRNA colored based on the indicated heat map. Vehicle-treated macaques shown in brown font and Ib-Tat mRNA-LNP-treated macaques black font. Values below the limit of detection given assay conditions are italicized and in grey fill (see Supplementary Methods for further description). **D)** Kinetics of cavRNA over the 72 hours following Ib-Tat mRNA-LNP (blue) or empty vehicle (open, brown line) infusion. **E)** Area-under-the-curve analysis of panel **D** comparing cavRNA levels over 72 hours between macaques that received Ib-Tat mRNA-LNP or vehicle (student’s t test, *p < 0.05). **F)** cavRNA:cavDNA ratio for all groups of macaques depicted as a heatmap with values taken from panel **C**. White boxes indicate samples for which cavRNA was not detected (n.d.) and ^ indicates samples for which cavDNA was below the limit of detection and thus set to an imputed minimal copy number for sample input (see Supplementary Methods for further description of calculations). **G)** AST and **H)** ALT values throughout the study aligned based on time of Ib-Tat mRNA-LNP infusion for each macaque.

Consistent with observations in hu-mice, infusion of Ib-Tat mRNA-LNP in RMs was associated with transient on-cART viremia (**Fig. 5B**). One RM, CX55, exhibited low-level on-cART viremia between 15-20 copies/ml on days 1, 3, and 4 post-infusion (**Fig. 5B**). Three of six treated RM (DG56, DI48, CX55) exhibited detectable plasma viral RNA in 1 or 2 replicate measurements from samples collected 2 weeks post-infusion (**Fig. 5B**).

Next, we assessed viral transcriptional activity by measuring cell associated viral RNA (cavRNA) and DNA (cavDNA) within PBMCs (*22*). Between 6 and 72 hours post-infusion, all Ib-Tat mRNA-LNP treated macaques, regardless of dose, demonstrated an increased cavRNA level (**Fig. 5C-E**). Although the magnitude and kinetics varied among RMs, AUC analysis across this time interval revealed a significantly greater cumulative cavRNA induction in treated animals compared to controls (**Fig. 5E**). For some specimens, levels of cavDNA were below the assay threshold, precluding precise calculation of caRNA:cavDNA (*22*). To explore possible impact on transcription, we conservatively calculated cavRNA:cavDNA using the imputed cavDNA limit of detection. Ib-Tat mRNA-LNP treated RMs demonstrated a dose-dependent increase in this imputed cavRNA:cavDNA ratio, consistent with enhanced viral transcriptional activity (**Fig. 5F**). Consistent with cavDNA measurements following treatment, intact proviral DNA levels were low in nearly all RM (**Fig. S10**). These data demonstrate that Ib-Tat mRNA-LNP infusion induces viral transcription in SHIV-infected, cART-suppressed macaques.

Infusions were well tolerated without clinical signs of adverse effects, and most laboratory parameters remained stable. Treated macaques exhibited transient, mild elevations in aminotransferases that rapidly normalized (**Fig. 5G-H**), together with transient leukocytosis (**Table S2**). Collectively, our findings establish that targeted Tat mRNA delivery rapidly, safely, and transiently induces viral transcription during suppressive cART across two *in vivo* models of HIV-1 persistence.

## Discussion

Here, we describe a targeted mRNA intervention that transiently induces HIV-1 transcription *in vitro* and *in vivo* despite suppressive antiretroviral therapy. Delivery of an engineered Tat variant using Ib-mRNA-LNP potently transactivated HIV-1 in cell lines and primary systems with limited perturbation of host transcriptional and epigenetic programs. The use of a targeted mRNA-LNP platform permitted extension to *in vivo* studies in both hu-mice and rhesus macaques, where Tat mRNA delivery induced lentiviral gene transcription and on-cART viremia without safety signals. These findings establish a framework for combining targeted HIV-1 transactivation with cure approaches designed to promote clearance of reservoir cells.

A major advance of this study is the demonstration that targeted mRNA delivery to primary human and rhesus CD4^+^ T cells using an approach previously established in mice (*12*). Resting T cells have historically represented a major obstacle for nucleic acid delivery because of their resistance to transfection and gene expression (*12*, *15*). By combining antibody-mediated targeting with nucleoside-modified mRNA-LNP, we achieved efficient delivery to CD4^+^ cell populations that harbor the HIV regardless their differentiation stage while minimizing broader perturbation of host cellular programs. More broadly, these findings highlight the emerging potential of targeted mRNA therapeutics to access anatomically distributed and transcriptionally restricted reservoir populations that have historically been difficult to manipulate.

Latency reversal by Ib-Tat mRNA-LNP was observed across complementary model systems, including cell lines, primary cells, humanized mice, and rhesus macaques. In both *in vivo* models, Tat mRNA delivery rapidly and transiently enhanced viral transcription, establishing the feasibility of selectively inducing Tat activity *in vivo*. Future studies incorporating more extensive tissue sampling will be crucial to define its activity within lymph nodes and other tissue reservoirs, particularly in the setting of intact immune architecture. Moreover, hu-mouse models do not fully recapitulate stable long-term HIV latency because of model-specific constraints and the relatively short duration of infection. Nevertheless, the concordance of findings across models reported here and elsewhere (*13–16*) strengthens the biological relevance of Tat-mediated transactivation across distinct reservoir models.

Our findings also provide insight into the biology transcriptional regulation of HIV persistence. Although HIV-1 reservoirs were historically considered transcriptionally silent, increasing evidence has revealed that proviruses span a spectrum of transcriptional activity (*21*, *23*). The detection of TAR mRNA transcripts in 89-100% of PBMCs harboring a DNA provirus during cART (*6*), together with previous studies (*13*, *15*, *16*), supports inefficient Tat-dependent transcriptional elongation as an important barrier to viral gene expression. At the same time, insufficient Tat expression is unlikely to be the sole determinant of HIV-1 latency (*14*, *24–27*). Rather, our data support a model in which Tat insufficiency can operate alongside cellular and epigenetic constraints that together limit productive viral gene expression.

Mechanistically, this LRA likely has greatest impact on cells primed for proviral transcription, which poses benefits and shortcomings. Transcriptionally active reservoir cells may be particularly important to target, as persistent low-level viral transcription has been increasingly implicated in chronic immune activation and inflammation (*28*). Conversely, more deeply transcriptionally restricted proviruses may require relief of additional regulatory blocks to reactivate. Consistent with this framework, Tat mRNA enhanced reactivation when combined with mechanistically distinct LRAs (**Fig. 1J. S2**). As future studies define the kinetics and spectrum of viral gene reactivation, we will be able to select clearance strategies to maximize reservoir elimination. For instance, we observed efficient p24 production following treatment with Ib-Tat mRNA-LNP, suggesting that combination with TACK molecules (*29*) may warrant further investigation.

Despite these advances, critical challenges remain. Many mechanistic analyses were performed in cell line models, which do not capture the diversity and complexity of the reservoir *in vivo*. While we complemented these studies with experiments using primary cells, the rarity and heterogeneity of proviral-containing cells preclude precise measurements. Consequently, the proportion of the reservoir reached and reactivated by Tat mRNA—and by LRAs more generally—remains uncertain. Tat mRNA also induced HIV-1 RNA and reporter expression in J-Lat cells without broad increases in proviral chromatin accessibility. Whether this reflects features of the model, transient transcriptional activation insufficient to induce widespread chromatin remodeling, or properties of the engineered Tat variant requires further investigation. Finally, Ib-Tat mRNA-LNP was evaluated *in vivo* during relatively short periods of suppressive cART rather than after prolonged cART. Future studies should determine its activity after long-term suppression and whether intervention at distinct stages, including cART initiation, influences reservoir establishment or subsequent inducibility.

Together, these studies demonstrate that targeted mRNA-LNP delivery can be used to manipulate a viral transcriptional program *in vivo*. The preferential induction of lentiviral transcription with limited perturbation of host cellular programs distinguishes this strategy from broadly acting LRAs. Beyond latency reversal, targeted delivery of transiently expressed viral or host regulatory proteins *in vivo* provides a platform for mechanistic interrogation of HIV persistence and a potential framework for combination HIV cure strategies.

## Acknowledgements

We would like to thank BioQual for assistance in completing nonhuman primate studies and the Laboratory of George Shaw for providing the SHIV stock. We thank Emily Hiserodt (Philadelphia FIGHT) and Kenneth Lynn (University of Pennsylvania) for participant recruitment. We would like to thank Max Eldabbas, Emileigh Maddox, Tanishk Sinha, and Jiayi Shu of the Human Immunology Core at the Perelman School of Medicine at the University of Pennsylvania for assistance with the collection and isolation of PBMCs. The HIC is supported in part by NIH P30 AI045008 and P30 CA016520. We thank the Penn and Duke Center for AIDS Research for institutional support, its core facilities, and access to equipment. We thank Carol Chaney and Bonnie Howell (Merck, Inc.) for conducting p24 measurements. We thank the Penn and Wistar Flow Cytometry Core for support in data acquisition and the Wistar Genomics and Bioinformatics Cores for assistance in generating and analyzing bulk RNAseq data. Further, we thank the Quantitative Molecular Diagnostics Core of the AIDS and Cancer Virus Program at the Frederick National Laboratory for Cancer Research for viral load analysis of NHP specimens.

## Funding

National Institute for Allergy and Infectious Diseases New Innovator’s Award DP2 AI184637 (E.F.K.)

National Institutes of Health BEAT-HIV Consortium UM1 AI164570 (E.F.K., V.H.W., K.J.B., M.R.B., L.J.M., D.T.C, D.W.)

National Institutes of Health Duke CIAVCR UM1 AI169633 (E.F.K., K.J.B., W.W., B.F.H., G.F., M.R.B., D.W.)

National Institutes of Health ERASE HIV Consortium UM1 AI164562 (E.F.K., V.H.W., A.F., P.K., M.R.B., D.W.)

National Institutes of Health iCure Consortium UM1 AI191272 (E.F.K., K.J.B., L.J.M., D.T.C, D.W.)

Penn Measey Scholars in Molecular Medicine (E.F.K.)

National Institutes of Health Combined Adult and Pediatrics Infectious Disease Postdoctoral Training Grant T32AI118684 (E.F.K.)

National Institutes of Health Grant OD036199 (P.K.)

National Institutes of Health Grant AI186809 (P.K.)

National Institutes of Health Grant AI145164 (P.K.)

National Institutes of Health Grant AI186810 (D.T.C)

Canadian Institutes of Health Research Grant #197728 (A.F., P.K., E.F.K.)

Canada Research Chair in Viral Envelope Glycoproteins, Tier 1 (A.F., CRC-2025-00232)

Jacobs Fund of the Philadelphia Foundation (L.J.M.)

Herbert Kean, M.D. Family Professorship (L.J.M.)

Penn Institute for RNA Innovation (E.F.K., D.W.)

University of Pennsylvania Department of Medicine, Division of Infectious Diseases (E.F.K.)

Wistar Institute (L.J.M.)

This project has been funded in part with federal funds from the National Cancer Institute, National Institutes of Health, under Contract No. 75N91019D00024. The content of this publication does not necessarily reflect the views or policies of the Department of Health and Human Services, nor does mention of trade names, commercial products, or organizations imply endorsement by the

U.S. Government.

## Author Contributions

Conceptualization: E.F.K., V.H.W., D.T.C., D.W.

Analysis: E.F.K., V.H.W., F.P.P., H.K., A.A., A.K., J.L., A.F., G.F., P.K., D.T.C., D.W.

Funding Acquisition: E.F.K., W.W., A.F., M.R.B., L.J.M., G.F., P.K., D.T.C., D.W.

Methodology: E.F.K., V.H.W., F.P.P., H.K., A.A., J.N., J.R., K.R., F.S., R.R., M.M.H.S., C.B., S.M., M.H., V.S., L.Z., S.L.T.B., M.S.A., P.U., J.S., O.U., M.F., E.R., P.S., T.H.L.Y., T.P., H.N., H.P., Z.Y., E.H., A.K., P.T., K.M., K.J.B., I.T., W.W., B.F.H., J.L., A.F., P.J.C.L., Y.K.T., M.R.B., L.J.M., G.F., P.K., D.T.C., D.W.

Project Administration: E.F.K., W.W., B.F.H., J.L., A.F., P.J.C.L., Y.K.T., M.R.B., L.J.M., G.F., P.K., D.T.C., D.W.

Resources: E.F.K., V.H.W., F.P.P., H.K., J.L., A.F., P.J.C.L., Y.K.T., M.R.B., L.J.M., G.F., P.K., D.T.C., D.W.

Supervision: E.F.K., K.J.B., I.T., W.W., B.F.H., J.L., A.F., P.J.C.L., Y.K.T., M.R.B., L.J.M., G.F., P.K., D.T.C., D.W.

Validation: E.F.K., V.H.W., F.P.P., H.K., G.F., P.K., D.T.C., D.W.

Visualization: E.F.K., V.H.W., F.P.P., P.K., D.T.C.

Writing: E.F.K., V.H.W., P.K., D.T.C.

## Competing Interests

E.F.K. and D.W. are inventors on a patent application using the technology described in this manuscript for lentiviral reactivation.

## Data, code, and materials availability

All sequencing data from single-cell experiments are deposited in the NCBI Gene Expression Omnibus under accession number GSE344402 and GSE344901. The code for single-cell RNA sequencing analysis, including code relevant for figures, is available on GitHub and is archived on Zenodo. All data needed to evaluate the conclusions in the paper are present in the paper or the Supplementary Materials. Acuitas Therapeutics will provide the LNP used in this work under a material transfer agreement (MTA) to investigators who wish to test them in their studies. All other materials used or generated in this study are commercially available or will be supplied upon reasonable request by Penn MTA to E.F.K.. Penn MTA templates are available at https://researchservices.upenn.edu/areas-of-service/systems/research-inventory-system/material-transfers/ and outline the key terms and conditions that Penn typically requires for the transfer of its materials to outside parties.

## Supplementary Materials

Materials and Methods

Figs. S1 to S10

Tables S1 Data S1

