## Supplemental Materials for "Targeted Tat mRNA delivery transactivates HIV-1 and SHIV expression *in vivo* despite suppressive therapy"

### Supplementary Materials

#### Materials and Methods

##### mRNA synthesis and LNP encapsulation

Codon-optimized inserts encoding Tat variants, enhanced GFP, and Luciferase were cloned (Genscript) into an *in vitro* transcription (IVT) expression vector as previously described (*30*, *31*). Nucleoside-modified mRNA were generated using the MEGAscript T7 Transcription Kit (Life Technologies), linearized DNA templates, m1Ψ-5′-triphosphate (TriLink) instead of UTP, and the trinucleotide cap1 analog, CleanCap (TriLink) as previously described (*30*). Two to three rounds of cellulose purification were used to remove double-stranded products from the synthesized mRNA (*32*), with number of rounds needed determined empirically. Briefly, post-purification mRNAs were transfected into monocyte-derived dendritic cells, which were in turn assayed for interferon-alpha production (*33*). If mRNA preparations induced interferon signaling, they were re-purified until signal was eliminated. All mRNAs were analyzed for degradation and appropriate size using gel electrophoresis and stored at −20°C. mRNA was encapsulated into four-component LNP using a self-assembly process as previously described (*31*, *34*). Briefly, an ethanolic mixture of component lipids [an ionizable cationic lipid, distearoylphosphatidyl-choline, cholesterol, and a polyethylene glycol (PEG) lipid] was mixed with the aqueous mRNA solution at an acidic pH. The ionizable cationic and PEG lipids and LNP composition are described in patent application WO 2017/004143A1.

##### Generation of Ib-Tat mRNA-LNP

Ibalizumab (Theratechnologies) was conjugated to mRNA-LNP using the post-insertional SATA-maleimide chemistry outlined previously (*35–37*). Briefly, Ibalizumab was functionalized with SATA (N-succinimidyl S-acetylthioacetate). Hydroxylamine hydrochloride (0.5M) was added to deprotect thiol groups and the solution was run through a Zeba desalting spin columns (Thermo Scientific). In parallel, micelles composed of mPEG-DSPE and mPEG-maleimide were incubated with mRNA-LNP at 37°C for three hours. The functionalized ibalizumab and maleimide-containing mRNA-LNP were then mixed and the reaction proceeded at 4°C overnight. To remove unconjugated Ibalizumab, the mixture was then purified using size exclusion chromatography (Sepharose CL-4B, Cytiva) and targeted mRNA-LNP-containing fractions were combined and concentrated via centrifugation using 10kDa filter Vivaspin columns (Cytiva). Concentration and encapsulation was determined by performing a Quant-iT RiboGreen RNA assay (ThermoFisher). Conjugated mRNA-LNP were stored at -80°C in 10% sucrose solution until usage.

##### TZM-bl Reporter Assays

Transactivation in TZM-bl cells (NIH HIV Reagent Program, obtained through BEI Resources, NIAID, NIH: TZM-bl Cells, HRP-8129) was measured as an increase in firefly luciferase reporter gene expression in the presence of Tat (mRNA transfection or protein treatment) compared to mock. TZM-bl cells were cultured as in previous studies (*38*, *39*). Tat or control mRNA was transfected using Lipofectamine 3000 (Invitrogen) per the manufacturer’s instructions. Luciferase Assay (Promega) was performed 1-3 days post-transfection and luminescence signal recorded by Synergy HTX plate reader (BioTek). TZM-bl transwell assays were performed as described above, but using transwell inserts (Corning) for transfected cells and 96-well plates for untransfected (bystander) cells. The transwell inserts were placed above bystander cells 18-24 hours after transfection. To assess for beta-galactosidase expression, transfected cells were fixed with in PBS containing 0.8% glutaraldehyde and 2.2% formaldehyde, washed with PBS thrice, and stained with an X-gal staining solution (4 uM magnesium chloride, 4uM potassium ferricyanide, 4 uM potassium ferrocyanide, and 400 ug/ml X-gal) (*40*). After a 3-hour incubation at 37°C, cells were washed with PBS and images collected. For luciferase assays, all conditions were performed in triplicate and replicates were combined to plot values. All experiments were repeated at least twice with consistent findings between experiments. Representative experiments are shown.

#### Reactivation in J-Lat Clones

J-Lat clones 6.3, 8.4, 9.2, 10.6, and 15.4 (NIH HIV Reagent Program, contributed by Dr. Eric Verdin, (*41*)) were treated with Tat mRNA-LNP or electroporated with naked mRNA (Lonza System). All conditions were performed in duplicate. Cells were plated in 1 mL of complete R10 medium (RPMI + 10% FBS + 1% penicillin/streptomycin + 2 mM L-glutamine) at a concentration of $1 \times 10^6$ cells/mL. The mRNA-LNP-cell culture mixtures were incubated at 37°C with 5% $CO_2$. For conditions longer than 24 hours, additional R10 media was added to the cells, and they were allowed to rest for the remainder of the time course. Samples were stained with Live/Dead Aqua Fixable Stain (Invitrogen) for 10 minutes at room temperature, washed, and resuspended in PBS. Samples were acquired on a BD LSR-II driven by FACS Diva Software and analyzed for percent GFP expression using FlowJo 10 software. All experiments were repeated twice or thrice with consistent findings between experiments. Representative experiments are shown.

#### J-Lat time course reactivation through live cell imaging

J-Lat clones 6.3, 8.4, 9.2, 10.6, and 15.4 were plated in triplicate per condition in fibronectin-coated 96-well plates (Corning, 3904) at 2.5 x $10^4$ cells in 200μL of complete R10 medium (RPMI + 10% FBS + 1% penicillin/streptomycin + 2 mM L-glutamine) per well and centrifuged briefly to adhere to plate. Cells were then treated with indicated concentrations of small molecule LRAs, Tat mRNA-LNP, or combinations of Tat mRNA-LNP and prostratin or romidepsin. HIV-1 reactivation was quantified by measuring GFP emission fluorescence every 3 hours for a total of 72 hours using the Incucyte® SX5 live-cell imaging system (Sartorius). Nine images were taken per well, and GFP signal was measured as Total Green Object Area ($μm^2$/image) and normalized by dividing by the 0-hour time point GFP signal to calculate fold-change in HIV reactivation.

#### Single-Cell Multiome Sequencing Sample Processing and Library Generation

J.Lat 10.6 cells were plated in 1 mL of complete R10 medium (RPMI + 10% FBS + 1% penicillin/streptomycin + 2 mM L-glutamine) at a concentration of $1 \times 10^6$ cells/mL. Cells were treated with either 2 μg per million cells of luciferase mRNA-LNP, Tat.R5M4 mRNA-LNP, or PMA/Ionomycin (16nM/1μM), and gently mixed. The mixtures were incubated at 37°C with 5% $CO_2$. For conditions longer than 24 hours, additional R10 media was added to the cells, and they were allowed to rest for the remainder of the time course. Before collecting cells for single-cell analysis, cell viability and GFP+ reactivation were assessed by flow cytometry on a BD LSR-II analyzer.

Buffer and cell preparation were performed as previously published, following the LLL permeabilization protocol (*42*). All subsequent cell preparation, including centrifugation, was performed at 10°C or on ice unless specified. After confirming viability and GFP reactivation, cells were collected, centrifuged at 500 × g for 5 minutes, and resuspended in 450 μL of PBS. Cells were fixed with 0.1% paraformaldehyde for 10 minutes at room temperature and quenched with 0.125M final glycine solution. Fixed cells were washed two times with Staining Buffer at 400 × g for 5 minutes. Cells were lysed with 100 μL of LLL lysis buffer (10 mM Tris-HCl pH 7.4, 10 mM NaCl, 3 mM $MgCl_2$, 0.1% NP40, 1% BSA, 1 mM DTT, 2 U/μl RNAse inhibitor) for 5 minutes. Cells were washed with 1mL of cold LLL wash buffer (10 mM Tris-HCl pH 7.4, 10 mM NaCl, 3 mM $MgCl_2$, 1% BSA, 1 mM DTT, 1 U/μl RNAse inhibitor) and the tube was inverted before pelleting the cells at 500 × g for 5 minutes. Cell pellet was resuspended with 10X Genomics Multiome 1x Nuclei Buffer, and complete cell permeabilization was confirmed using Trypan Blue staining. If aggregates were detected in the cell count, cells were filtered using a 40 μm FlowMi strainer (Sigma) and re-counted. Cells were diluted as needed according to the 10X Genomics User Guide *Chromium Next GEM Single Cell Multiome ATAC + Gene Expression protocol* (Version CG000338 RevF).

All final libraries were quantified using a Qubit dsDNA HS Assay Kit (Invitrogen) and analyzed using a High Sensitivity D1000 DNA tape (Agilent) on a TapeStation D4200 (Agilent).

#### Single-Cell Multiome Library Sequencing

Sequencing was performed on the NovaSeq 6000 platform (Illumina) with a target of at least 25,000 reads per cell for ATAC libraries and 25,000 reads per cell for RNA libraries. Libraries were denatured and diluted according to the Illumina NovaSeq 6000 *Protocol A: Pool and Denature Libraries for Sequencing* (Standard Loading, Document #1000000106351 v03). Additionally, 1-2% PhiX was added to the library pool for quality control and enhanced diversity (1% for ATAC libraries, and 2% for GEX libraries). Sequencing geometries followed the cycle length outlined in the User guide 10X *Chromium Next GEM Single Cell Multiome ATAC + Gene Expression protocol* (Version CG000338 RevF).

#### Single-Cell 3’ RNA Sequencing Sample Processing and Library Generation

2 million peripheral blood mononuclear cells (PBMCs) from 4 donors (2 male, 2 female) were plated in complete R10 medium (RPMI + 10% FBS + 1% penicillin/streptomycin + 2 mM L-glutamine) at a concentration of $1 \times 10^6$ cells/mL. Cells were treated with either 0.5 μg per million cells of Ib-empty LNP, Ib-Luc mRNA-LNP, Ib-Tat mRNA-LNP, or left untreated, and gently mixed. The cells were incubated overnight (~24 hours) at 37°C with 5% $CO_2$.

All subsequent cell preparation and antibody staining steps, including centrifugation, were performed at 10°C or on ice. After overnight incubation, cells were collected, centrifuged at 500 × g for 5 minutes, and resuspended in 1 mL of ice-cold staining buffer (PBS + 2% BSA + 0.01% Tween-20). Cells were then spun again at 400 × g for 5 minutes and resuspended in 22.5 μL of staining buffer. Next, 2.5 μL of TruStain was added to each sample and incubated on ice for 10 minutes.

Following this incubation, each donor sample was stained with a unique hashing antibody (HTO, TotalSeq-A Hashing, BioLegend) following the manufacturer’s instructions. The antibodies were diluted in 25 μL of staining buffer and added to the cells for a final staining volume of 50 μL. After a 30-minute incubation on ice, cells were washed three times with ice-cold staining buffer, counted, and equally pooled based on experimental condition in the staining buffer, targeting ~250,000 cells per donor. The pooled samples were then filtered through a 40 μm FlowMi strainer (Sigma) and counted again before being diluted to the 10X Genomics recommended concentration. Cell number was targeted to 40,000 cells (4 wells) per condition pool, allowing for approximately 10,000 cells to be analyzed per donor per condition. Samples were processed using the Chromium X platform (10X Genomics). Single-cell sequencing library preparations for the RNA modality followed the 10X Genomics User Guide *Chromium Next GEM Single Cell 3’ Reagents Guide v3.1 (Dual Index)* (CG000315 Rev E), with the exception of spiking in HTO additive primers at step 2.2 to amplify HTO sequences. Specifically, 1 μL of 0.1 μM HTO additive primer (sequence: GTGACTGGAGTTCAGACGTGTGCTCTTCCGAT*C*T) was added to each individual sample preparation.

HTO single-cell sequencing library preparation followed the antibody manufacturer’s protocol (BioLegend) and was conducted as described by the Satija Lab on citeseq.worldpress.com. Briefly, at step 2.3d of the 10X protocol, 60 μL of supernatant was collected and mixed with 140 μL of SPRIselect reagent (Beckman Coulter), washed twice with 80% ethanol, and eluted with 45 μL of EB buffer (Qiagen).

For the HTO modality, antibody-derived oligomers were amplified and indexed by mixing 45 μL of eluate with 50 μL of KAPA HiFi HotStart ReadyMix (KAPA Biosystems) and 5 μL of forward/reverse indexing primers (BioLegend). The PCR amplification settings for the HTO modality were as follows: 95 °C for 3 minutes; 8–12 cycles of: 95 °C for 20 seconds, 64 °C for 30 seconds, 72 °C for 20 seconds, 72 °C for 5 minutes; and then samples were held at 4 °C.

Post-amplification, HTO libraries were purified with 120 μL SPRIselect cleanup and eluted with 30 μL of EB buffer. All final libraries were quantified using a Qubit dsDNA HS Assay Kit (Invitrogen) and analyzed using a High Sensitivity D1000 DNA tape (Agilent) on a TapeStation D4200 (Agilent).

#### Single-Cell 3’ RNA and HTO Library Sequencing

Sequencing was performed on the NovaSeq 6000 platform (Illumina) with a target of at least 25,000 reads per cell for RNA libraries and 1,000 reads per cell for HTO libraries. Libraries were denatured and diluted according to the *Illumina NovaSeq 6000 Protocol A: Pool and Denature Libraries for Sequencing (Standard Loading, Document #1000000106351 v03).* Additionally, 1% PhiX was added to the library pool for quality control and enhanced sequence diversity.

#### Downstream analysis for single-cell multiome

Sequenced libraries were demultiplexed using cellranger-arc (v2.0.2; 10X Genomics) for GEX/ATAC modalities. ATAC libraries underwent index hopping filter with index-hopping-filter (10X Genomics). Filtered ATAC and GEX libraries were processed into cell by gene matrices using cellranger-arc with a chimeric human + integrated JLat 10.6 genome. After alignment, barcodes associated with multiplets were detected using AMULET ((*43*), false discovery rate (FDR)-corrected (Benjamini–Hochberg method) P value > 0.01 is denoted as a multiplet; default parameters).

Fragment files from the cellranger-arc output were loaded into ArchR (*44*) and filtered for singlet barcodes identified with AMULET. The filtered feature barcode matrices for the RNA modality (output of cellranger-arc count) were also loaded into ArchR and Seurat (*45*). Only cell barcodes with both valid ATAC and RNA counts were kept for additional processing. Cells were further filtered by a stringent criteria of quality control metrics: transcription start site enrichment score >= 10, log(number of unique ATAC fragments) >= 3.5, number of detected genes with RNA modality > 500, number of detected genes with RNA modality < 6000, and percentage of mitochondrial-associated RNA counts < 10%. Iterative latent semantic indexing (LSI) was performed using ArchR on the ATAC and RNA modalities to generate a reduced dimensional space. Batch effects were corrected by chip (*i.e.*, experimental run) information using Harmony

(*46*). Both ATAC and RNA LSI spaces were used to generate clusters with a combined Seurat and ArchR approach. Differential analysis was performed using Seurat and graphs were made using ArchR, Seurat, ggplot2, and patchwork. Downstream analysis code is available via https://github.com/betts-lab/tat-multiome-analysis. FASTQ and processed files are deposited in GEO under accession number GSE344402.

#### Downstream analysis for single-cell 3' RNA and HTO analysis

Sequenced libraries were demultiplexed using cellranger (v7.1.0; 10X Genomics) for GEX or bcl2fastq2 (v2.20.0.422; Illumina) for HTO. Fastq files for GEX were processed using cellranger into cell by gene matrices. HTO fastq files were aligned to a catalog of HTO barcodes and counted using a Snakemake pipeline with kallisto and bustools (*47*) (https://github.com/betts-lab/scc-proc). Output files from cellranger and bustools were loaded into Seurat. Cells were quality control filtered by the following metrics for the GEX modality: number of features > 200, number of features < 6000, and percent of mitochondrial reads < 12.5%. HTO barcode counts were normalized (centered-log ratio) and unhashed using the MULTIseqDemux function in Seurat. Only singlet and unhashed cells were kept for downstream analysis. Batch effect correction was performed using Harmony based on chip and donor. Dimensional reduction and clustering were performed on the GEX modality. Cells were annotated using Seurat’s reference anchor transfer with the multimodal PBMC reference dataset (*48*). Differential gene expression analysis was then performed with the FindMarkers function in Seurat. Graphs were generated using Seurat, ggplot2, ComplexHeatmap, and patchwork. Downstream analysis code is available via https://github.com/wuv21/cd4-targeting-lnp-tat. FASTQ and processed files are deposited in GEO under accession number GSE344901.

#### Bulk RNAseq and analysis

$CD4^+$ T cells isolated from 3 people without HIV were plated in duplicate at $2x10^6$ cells per well in 24-well plates in complete R10. Duplicate wells were treated with 1 µg of Ib-Tat mRNA-LNP, 1 µg of Ib-ZsGreen mRNA-LNP, romidepsin (0.1 µM), or left untreated. Cells were harvested at 24-hours post treatment and total RNA was extracted using TRIzol (Invitrogen), following the manufacturer’s instructions. Libraries for whole transcriptome mRNA sequencing were prepared using the Stranded mRNAseq Library Prep kit (Illumina, San Diego, CA) as per manufacturer’s instructions starting with an input of 100 ng of RNA and 13 cycles of final PCR amplification. Library size was assessed using the 4200 TapeStation and the High-sensitivity DNA 5000 assay (Agilent, Santa Clara, CA). Concentration was determined using the Qubit Fluorometer 2.0 (Thermofisher, Waltham, MA). Next Generation Sequencing with a paired-end 2x76 bp run length was performed on the NextSeq2000 platform (Illumina, San Diego, CA). A minimum of 30M reads per sample was acquired for each sample.

RNA-seq data was aligned using STAR (*49*) algorithm against hg19 human genome version and RSEM v1.2.12 software (*50*) was used to estimate read counts and FPKM values using gene information from Ensemble transcriptome version GRCh37.p12. Genes with at least 10 counts in each replicate of at least one experimental group were considered expressed and taken for further analysis (n=15,257). Raw counts were used to estimate significance of differential expression differences between treatment groups using DESeq2 (*51*) using donor as a covariate in the statistical model and genes were considered significant if passed FDR<5% threshold unless stated otherwise. Spearman correlation was used to estimate significance of association of treatment effects. Significance of overlap was tested using hypergeometric test. Gene set enrichment analysis was done using QIAGEN's Ingenuity® Pathway Analysis software (IPA®, QIAGEN Redwood City,www.qiagen.com/ingenuity) using “Canonical pathways” option. Significantly enriched pathways at FDR<5% that were predicted by IPA to change activation (Z score of at least 2) were reported. The data was deposited to NCBI GEO database under accession number GSE338047.

#### Annexin V Viability Assessment of Tat mRNA-LNP on Purified Human $CD4^+$ T cells

Primary $CD4^+$ T cells (Penn HIC) were treated with Ib-Tat mRNA-LNP, anti-CD2/CD3/CD28 (STEMCELL Technologies), or nothing and incubated for 72 hours. At the time of harvest, an aliquot of cells was resuspended in 70% ethanol. Cells were stained with Annexin V (BD Pharmingen PE Annexin V Apoptosis Detection Kit, cat#559763) and Live/Dead Aqua (Invitrogen, 1:60, 5 µL). All samples were washed with PBS and resuspended in 1X Annexin V Binding Buffer for staining and fixed in 1X Annexin V Binding Buffer with 1% PFA. Samples were acquired on a BD LSR-II driven by FACS Diva Software and analyzed using FlowJo 10 software.

#### T cell viability, activation, and memory markers following PBMC treatment

Cryopreserved human PBMCs from 15 PWH were thawed and plated in technical duplicate before treatment with Ib-mRNA LNP encapsulating Tat mRNA or ZsGreen mRNA at 1 µg/million cells, romidepsin at 0.25 µM, or PMA/Ionomycin at 0.405 µM/6.7 µM. After 24 hours or 72 hours, cells were harvested, washed and resuspended in FACS buffer (PBS, 2% FBS, 2mM EDTA), and stained at 4C for 30 minutes with Live/Dead fixable blue dead cell stain (Invitrogen, L23105) and a cocktail of monoclonal antibodies to detect surface antigens: anti-CD14-BUV395 (BD Biosciences, 563562), anti-CD19-PerCP/Cy5.5 (BioLegend, 363016), anti-CD3-BUV496 (BD Biosciences, 612940), anti-CD4-BV785 (BioLegend, 317442), anti-CD8-APC/Cy7 (BioLegend, 344714), anti-CCR5-PE (BioLegend, 313707), anti-CCR7-AF647 (BioLegend, 353218), anti-CD25-AF700 (BioLegend, 356118), anti-CD27-BV650 (BioLegend, 302828), anti-CD45RO-BUV805 (BD Biosciences, 748367), anti-CD69-BV605 (BioLegend, 310938), anti-CD127-BUV737 (BD Biosciences, 612794), anti-HLA-DR-PE/Cy7 (BioLegend, 307616), anti-PD-1-BV421 (BioLegend, 329920). After staining, cells were washed with FACS buffer, before resuspension in 1% PFA and subsequent data acquisition on a BD FACSymphony A5 SE flow cytometer (BD Biosciences). Data were analyzed using FlowJo (Tree Star).

#### Intracellular p24 staining

Human peripheral blood mononuclear cells (PBMCs) from 6 people without HIV and 6 PWH obtained by leukapheresis and Ficoll-Paque density gradient isolation were cryopreserved in liquid nitrogen until further use. Upon thawing PBMCs, $CD4^+$ T cells were purified by negative selection using immunomagnetic beads per the manufacturer’s instructions (StemCell Technologies, Vancouver, BC). Purified $CD4^+$ T cells ($5$-$10 \times 10^6$) were resuspended at $2 \times 10^6$ cells/mL in RPMI containing 10 % of Fetal Bovine Serum and antiretroviral drugs (200 nM raltegravir and 200 nM lamivudine). Cells were rested at least 1 hour before stimulation with PMA (162 nM) and ionomycin (1 µg/mL) (24h) or with Ib-Tat mRNA-LNP (1 µg per $1 \times 10^6$ CD4 T cells) (40h). Following stimulation, cells were collected, resuspended in PBS and stained with a Live/Dead viability dye (Thermo Fisher Scientific, L34957) for 30 min at 4°C. Cells were then washed, resuspended in staining buffer (PBS + 4% human serum (Atlanta Biologicals, 540110)), and then stained for 30 min at 4°C with anti-CD3 (UCHT1-BUV395), anti-CD4 (OKT4-BUV496), and anti-CD8 (RPA-T8-BV786) mAbs. Following surface staining, cells were washed, fixed in 4% paraformaldehyde (15 min, room temperature), permeabilized using the BD Perm Buffer (BD

Biosciences, 554723) (30 min at 4°C), and stained intracellularly with two anti-p24 mAbs (KC57-FITC, 28B7-APC) for 45 min at room temperature as previously described (*21*). Cells were then washed and resuspended in PBS for subsequent analysis. Data acquisition was performed on an LSRII (BD Biosciences) flow cytometer, and data were analyzed using FlowJo (Tree Star). The frequency of $p24^+$ cells, as well as the surface levels of CD4 on $p24^+$ and $p24^-$ cells were determined by flow cytometry by gating on viable $CD3^+CD8^-$ single cells.

#### HIV-1 Gag-p24 Single-Molecule Assay (SIMOA)

Previously frozen peripheral blood mononuclear cells (PBMCs) isolated from viral suppressed PWH were treated with Ib-Tat mRNA-LNP, control Ib-mRNA-LNP, or anti-CD3/CD28 beads and p24 was measured as previously described (*52*). Briefly, 20 million PBMCs cultured in a 12-well plate at a final volume of 2 mL complete R10 media plus 200 nM Raltegravir and 100 U/mL IL-2 and incubated at 37 °C and 5% $CO_2$ for 72 hours. On day 3, cells were removed from the incubator and counted using trypan blue stain to determine live cells. Cell pellets and culture supernatants were separated by gentle centrifugation. Cell pellets were lysed in SIMOA buffer (49% FBS, 49% Blocker™ Casein in PBS (Thermo-Fisher), 1x protease inhibitor cocktail, 1% triton), incubated for 30 minutes and stored at -80°C. Culture supernatants were inactivated using 10% triton (in PBS) to a final concentration of 1% and frozen at -80°C. Culture supernatants samples and lysates were thawed and mixed with anti-p24 conjugated magnetic beads. To elute the bound gag-p24, we added 100 μL 0.1% trifluoroacetic acid (TFA) elution buffer and then neutralized with 20 μL of 1M Tris-HCL at pH 9.0. Furthermore, residual p24 was obtained by way of eluting beads with 100 μL of 3% BSA in PBS, such that the combined volume of eluates was 200 μL. For analysis in the Quanterix HDX-1 platform, 140 μL of the samples were loaded in the machine in accordance with the Quanterix gag-p24 SIMOA kits. p24 levels were calculated using the four-parameter logistic regression curve fitting.

#### Construction and preparation of HIV-1 transmitted/founder nLuc reporter viruses

The infectious molecular clone of $HIV\text{-}1_{CH040}$ was used to generate reporter virus. Briefly, a codon optimized CG dinucleotide depleted nanoLuc luciferase sequence was inserted between the *env* and *nef* gene sequences and a 6ATRi sequence (IRES variant) was inserted upstream of *nef* to enable Nef expression at physiological levels (*53*, *54*). This $HIV\text{-}1_{CH040\text{-}nLuc}$ reporter virus plasmid was transfected into HEK293 cells using polyethylenimine (Cat# 23966, Polysciences). Virus containing culture supernatants were harvested at 48 hours, filtered and stored at -80°C and titered post-thawing using TZM-bl β-galactosidase assays (*55*). Titers were calculated as [(The number of blue stained cells)*(dilution factor)]/ (volume in mL) and denoted as IU/ml.

#### Humanized Mouse Studies

NOD.Cg-Prkdc^scid Il2rg^tm1Wjl/SzJ (NSG) mice (RRID: IMSR_JAX:005557) were purchased from the Jackson Laboratory were bred and maintained under specific pathogen-free conditions. Pups were engrafted with human umbilical cord blood–derived $CD34^+$ hematopoietic stem cells procured from the YALE YURS Biobank using protocols described in (*56*). All animal studies were performed with authorization from the Institutional Animal Care and Use Committee (IACUC) of Yale University.

Reconstitution levels were assessed by flow cytometric analysis of PBMC from humanized mice following staining with anti-human CD45-APC (HI30; BD Biosciences), CD3-Alexa Fluor 700 (UCHT1; BioLegend), CD4-PerCP (OKT4; BioLegend), CD8-V500 (SK1; BD Biosciences),

CD19-BV421 (SJ25C1; BioLegend), CD33–BV605 (P67.6; BioLegend), and CD11b–BV711 (ICRF44; BioLegend) in FACS buffer (PBS containing 0.5 mM EDTA and 1% FBS). Hu-mice were retro-orbitally infected with $HIV\text{-}1_{CH040\text{-}nLuc}$ (30,000 PFU) or administrated Ib-mRNA LNP at a dose of 10 µg per mouse in 100 µl PBS through the same route. Virus infection dynamics monitored by non-invasive whole body bioluminescence imaging and by assessment of plasma viral loads (pVL).

Plasma viral load (pVL) was quantified using a primer–probe set targeting gag (primer 6F: 5' -CATGTTTTCAGCATTATCAGAAGGA-3'; primer 84R: 5'-TGCTTGATGTCCCCCCACT-3' [600 nM]; probe: 5'-FAM-CCACCCCACAAGATTTAAACACCATGCTAA-Q-3' [100 nM]) (*57*).

For bioluminescence imaging, mice were anesthetized with nebulized Isoflurane/$O_2$ in an air-sealed chamber, and then injected intravenously via the retro-orbital sinus with 100 µl Nano-Glo substrate (Cat# N1120, Promega) diluted 1:50 in sterile PBS for nanoLuc luciferase reporter imaging and with D-luciferin (150 mg/kg in 100 µl sterile PBS, Cat# HY-12591B, MCE) for Firefly luciferase imaging. Whole-body bioluminescence images were acquired using an IVIS Spectrum imaging system (Revvity Inc) with auto-exposure settings controlled by Living Image software.

Once pVL exceeded $10^4$ copies /ml plasma and bioluminescent signals were detectable, hu-mice were treated subcutaneously with a daily three-drug cART regimen: tenofovir disoproxil fumarate (TDF, 5.1 mg/kg), emtricitabine (FTC, 40 mg/kg), and dolutegravir free base (DTG, 2.5 mg/kg). cART was administered $\geq$ 4 weeks and until study endpoint.

Tissues were digested with DNase I (10 IU/mL) and Collagenase D (1 mg/mL) at 37 °C for 30 minutes with gentle shaking, washed, and cells isolated using 33% Percoll in RPMI 1640. Red blood cells were lysed using ACK lysis buffer, and the remainder of the cells were either subjected to nucleic acid extraction or flow cytometric analysis after staining with the LIVE/DEAD™ Fixable Near-IR (780) Viability Kit (L34994, Invitrogen), followed by the antibodies described above.

#### Quantitative PCR analysis of cavDNA and RT PCR analysis of cavRNA in Hu-Mice

$CD4^+$ T cells were immunomagnetically purified from single cell suspensions prepared from blood, spleen, liver, lung and bone marrow using the EasySep human $CD4^+$ T cell enrichment kit (Cat # 19052, Stem Cell Technologies). Total DNA/RNA was isolated from these cells using AllPrep DNA/RNA kit (Cat# 80204, Qiagen).

For proviral DNA measurements, total DNA extracted from the HIV-1–infected ACH2 cell line, which contains a single integrated copy of $HIV\text{-}1_{LAI}$ per cell, was used as a positive control to generate standard curves for quantification. The eluted cellular DNA or DNA standards were directly subjected to two rounds of PCR amplification as described (*58*), with the amplification of a region within the HIV-1 gag gene. For cell-associated RNA (caRNA), RNA was converted into cDNA using a cDNA synthesis kit (Cat# 1708891, Bio-Rad) according to the manufacturer’s instructions. Quantitative synthetic HIV-1 RNA (Cat# VR-3351SD, ATCC) was used as a standard. Two PCR rounds were performed under the same conditions as the HIV-1 DNA assay described above.

#### Quantification and statistical analysis for data from hu-mouse studies

Statistical analyses were performed with the Prism software (GraphPad Prism). Grouped data were analyzed by one- or 2-way ANOVA followed by multiple comparisons (Dunnett, Tukey or Sidak post-hoc tests). Non-grouped analyses were performed using the Mann-Whitney test or Student’s t tests. Statistical significance was computed at $^{ns}P$ £ 0.5; $*P < 0.05$; $^{**}P < 0.01$; $^{***}P < 0.001$ and $^{****}P < 0.0001$. Number of animals and replicates for each experiment are shown in the figures or indicated in the figure legends.

#### Rhesus macaque study

##### Transactivation in rhesus macaque-SHIV model

Indian-origin rhesus macaques (*Macaca mulatta*) used in this study were housed and cared for at AAALAC-accredited facilities. All study protocols and veterinary procedures were approved by the Bioqual (Rockville, MD) Institutional Animal Care and Use Committee (IACUC #22-140P) under a memorandum of understanding with the Duke University IACUC and were conducted in accordance with established standard operating procedures.

Animals were previously infected with SHIV.BG505.332N.375Y.dCT generated using the SIVmac766 backbone generously provided by the Laboratory of George Shaw (*59*). All macaques were negative for the MHC class I alleles Mamu-A*01, Mamu-B*08, and Mamu-B*17. At study enrollment, animals were between 3.5 and 6.5 years of age and had been infected for approximately 9 months prior to initiation of daily subcutaneous combination antiretroviral therapy (cART) consisting of emtricitabine (FTC; 30 mg/kg, Gilead), tenofovir disoproxil fumarate (TDF; 5.1 mg/kg, Gilead), and dolutegravir (DTG; 2.5 mg/kg, ViiV Healthcare) (*60*). Studies were conducted in an unblinded manner. Animals were not randomly assigned to treatment groups; group allocation was based on body weight.

Whole blood was collected by venipuncture into EDTA tubes. Serum samples were collected concurrently using serum-separation tubes.

Animals received intravenous infusions of Ib-Tat mRNA-LNP at doses of 0.3 mg/kg (Group 1, n= 3) or 1.0 mg/kg (Group 2, $n = 3$), administered at months 5 or 8 following cART initiation. A control group received infusions of ibalizumab- empty LNP concurrent with Group 2 dosing.

Blood samples were collected prior to cART initiation (baseline/pre-bleed) and at weeks 4 and 6 following initiation of cART. Additional blood collections were performed immediately at the following times after infusion: 6 hours and then day 1, 2, 3, 8, 14, and 28.

Animals were closely monitored by Bioqual veterinary staff throughout the study, and no significant clinical abnormalities were observed. Safety and potential toxicity associated with Ib-Tat mRNA-LNP or Ib-empty LNP administration were evaluated using IDEXX BioAnalytics testing, including complete blood counts (CBC), serum chemistry panels, D-dimer, lactate dehydrogenase (LDH), gamma-glutamyl transferase (GGT), and markers of hepatic function (ALP, ALT, and AST) and renal function (blood urea nitrogen [BUN] and creatinine).

##### Quantitative plasma qRT PCR analysis of plasma SHIV RNA and PCR analysis of SHIV cavDNA and RT PCR analysis of SHIV cavRNA

Plasma SHIV RNA, and PBMC cell associated SHIV viral RNA (cavRNA) and SHIV viral DNA (cavDNA) were measured as described previously, using real time qPCR and qRT PCR assays targeting a highly conserved amplicon in gag, with both cell associated measurements normalized to diploid genome cell equivalents, based on quantitation of a single copy cellular sequence in the same extracted specimen (*22*). The SHIV transcriptional ratio was calculated as an index of viral RNA expression based on the measured cavRNA value divided by the measured cavDNA value (both normalized per $10^6$ diploid genome cell equivalents). For some specimens, levels of vDNA were below the assay threshold, which can vary as a function of the amount of specimen analyzed, precluding precise calculation of a caRNA:cavDNA value (*22*).

Given the input cell count and relative levels of viral nucleic acid, certain measurements of cavDNA and cavRNA were below the limit of assay detection. In an exploratory analysis, for such samples, a uniform conservative imputed value, corresponding to the highest, least sensitive cavDNA value that would have applied if the relevant sample had been positive (and correspondingly lowest estimated cavRNA:cavDNA value) was assigned for cavDNA. Those values are highlighted in **Figure 5C** both with grey background and italic font. In all further calculations, these values were treated as the imputed limit of detection, and thus represent a theoretical highest value. By treating the cavDNA as the limit of detection for each undetectable measurement in macaques that received Ib-Tat mRNA-LNP, this calculated ratio represents the most a conservative estimate of this ratio as the actual value is lower than the imputed limit of detection (0.12-0.25 SIV copies per million cell equivalents). Notably, both cavRNA and cavDNA were undetectable for five samples. For the control animals 36827 and 36848, data were available from an earlier timepoint and all but one cavRNA/cavDNA ratios were <1 (Figure 5F, untreated columns). No samples showed detectable cavDNA but undetectable cavRNA. Whenever the cavDNA was undetectable, a carat (^) is included in Figure 5F.

#### Intact Proviral DNA Assay

Total $CD4^+$ T cells were isolated using the EasySep Non-Human Primate $CD4^+$ T cell Isolation Kit (Stemcell Technologies) from PBMCs. Genomic DNA was isolated using the Allprep DNA/RNA mini kit (Qiagen). DNA concentration was measured using the Qubit dsDNA BR Assay kit (ThermoFisher Scientific). Intact SHIV genomes were quantified using a method published previously (*61*, *62*). Digital droplet PCR was performed on the QX200 Auto digital droplet PCR system with 250ng of DNA per well containing ddPCR 2x supermix for probes (no dUTP) (Bio Rad), 600nM each of Gag forward primer (5’-CACTCTGCAAGGCAATGCA-3’), Gag reverse primer (5’-CACTCTGCAAGGCAATGCA-3’), Env forward primer (5’-AGTGGTGCAGAGAGAAAAAAGAGC-3’), Env reverse primer (5’-GTC TGGCCTGTACCGTCAGC-3’), 200 nM of each probe for Gag (FAM-TTCCACATTTCCAGCAT-3IABkFQ) and Env (Hex-CCTTGGGTTCTTGGGA-3IABkFQ) for detecting SHIV intact genomes. The 2 hypermutation probes were for Gag (TTTTCTACATTTCTAGCAT-3IABkFQ) and Env (CCTTAGGTTCTTAGGAGC-3IABkFQ). 2LTR circles were measured using the 600 nM each of 2LTR forward primer (5’-CGCCTGGTCAACTCGGTACTC-3’) and reverse primer (5’-GGTACGATGCCTTCTTCTTTTTCTAAG-3’) and 200nM probe (FAM-CCCTGGTCT GTTAGGACCCTTTCTGCTTTG-3IABkFQ) coupled with the Env amplicon. Simultaneous quantification of DNA shearing was carried out by measuring two amplicons in the RPP30 of the host gene spaced at the same distance as the SHIV IPDA amplicons by using 500nM each of forward primer amplicon 1 (AGGATGCTCCGGGAGTATGTA), reverse primer amplicon 1 (CCTGCTTGTCACCTATATAACAT), forward primer amplicon 2 (ACAGACTCACACAATTTAGG), reverse primer amplicon 2 (ACATTCATGCCACTGCACTC) and 250nM of each of probe amplicon 1 (FAM-

TCAAGCTGGGAGACGGAAGAGTCAGT-3IABkFQ), probe amplicon 2 (HEX-ACAGGGTCTCACTTTGTTGTCCA-3IABkFQ) as described previously (*62*). The output of intact and total SHIV and 2LTR circle numbers were normalized to copies per million cells.

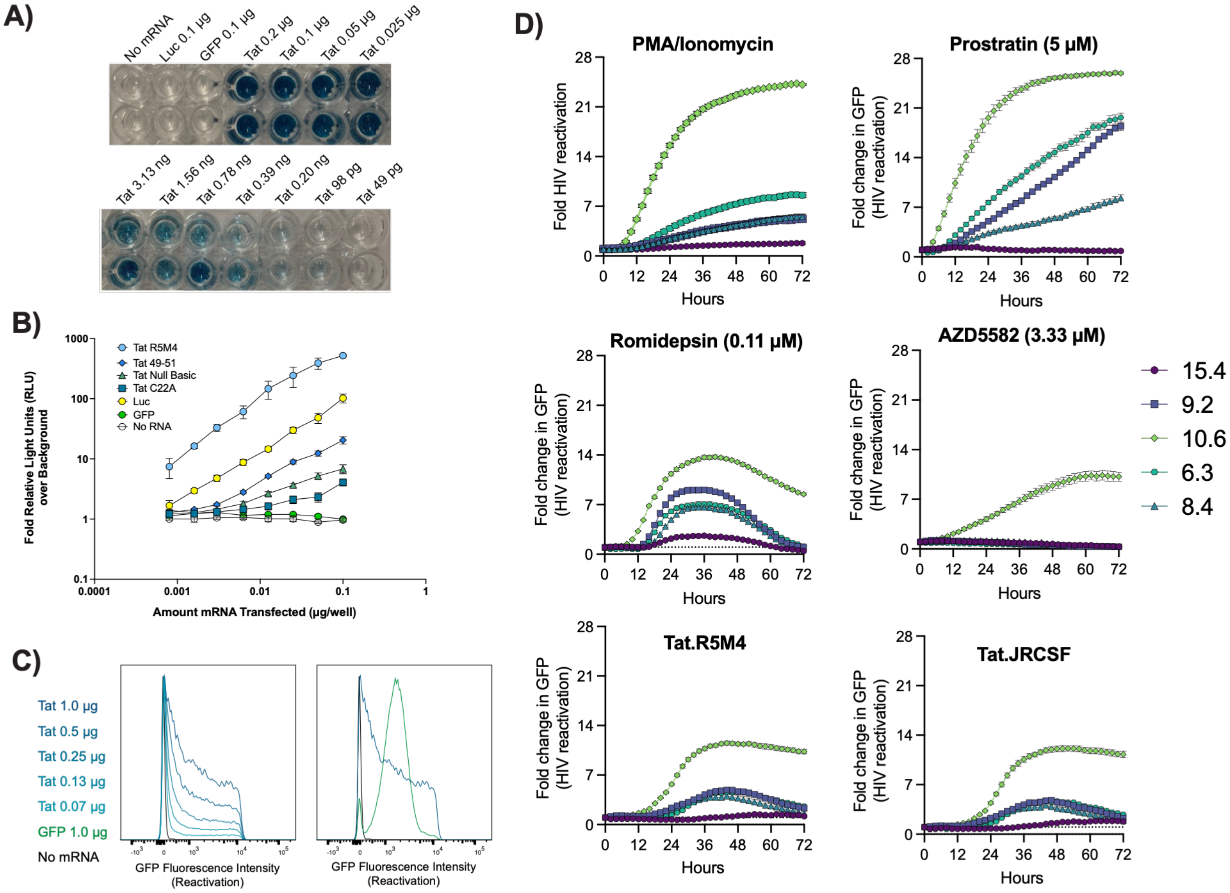

**Figure S1: Tat-mediated LTR transactivation in cell line models. A)** Images depicting Tat-mRNA mediated transactivation as indicated by blue cells generated by LTR-driven beta-galactosidase expression followed by staining with X-gal. **B)** Fold change in luciferase signal demonstrates the effect of mutations in known Tat functional domains on the transactivation when TZM-bl cells were transfected with Tat variant mRNA. **C)** Histograms depict GFP intensity following electroporation of J-Lat 10.6 cells with varying doses of Tat mRNA (left panel, blue lines, darker lines representing higher doses of Tat mRNA) or 1 µg/million cells of GFP mRNA (right panel, green). **D)** Fold change in GFP signal over 72 hours, and normalized to time zero, during live cell imaging of five J-Lat clones following treatment with indicated LRAs.

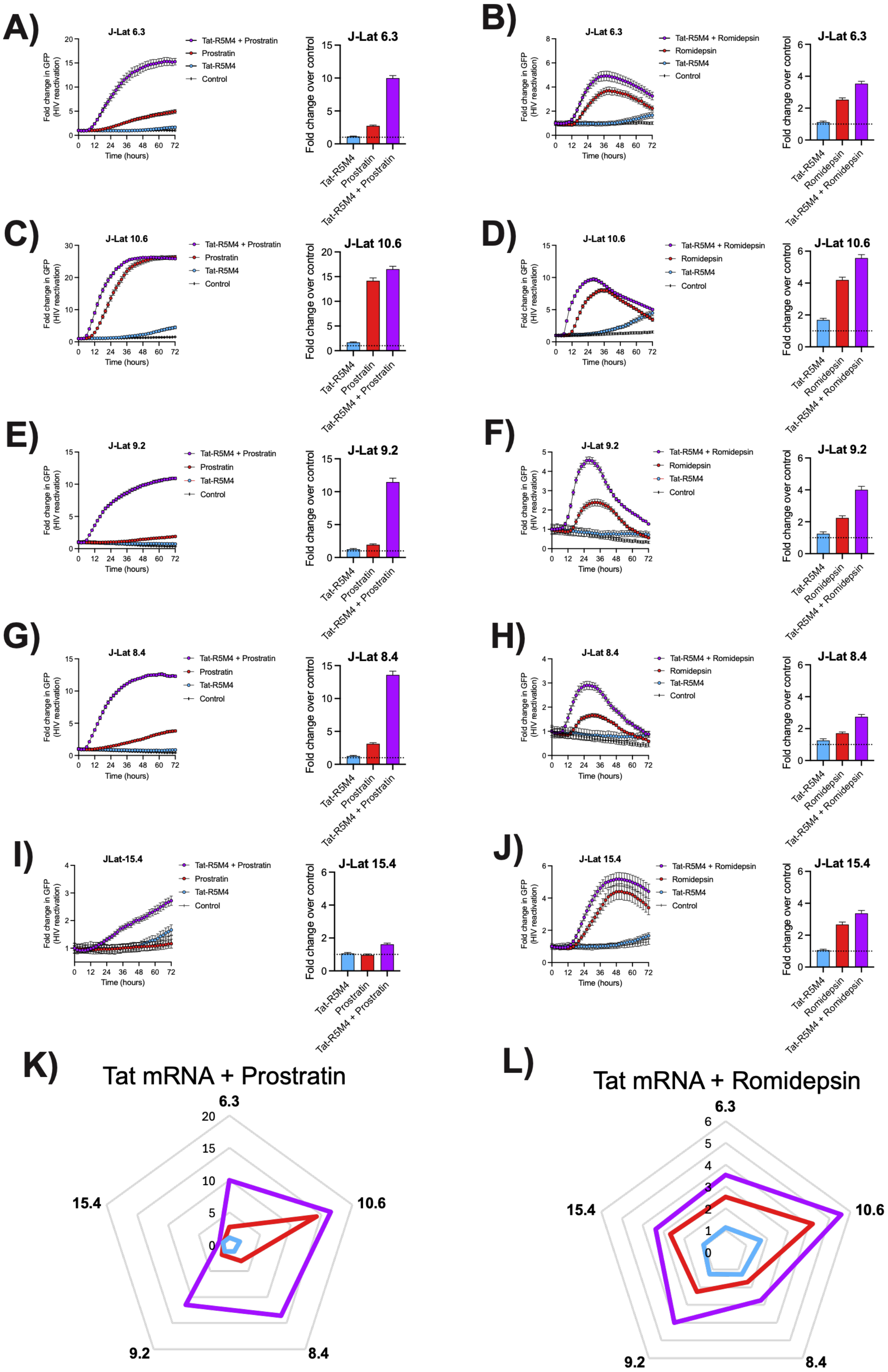

A)
J-Lat 6.3
Fold change in GFP (HIV reactivation)
0 5 10 15 20
0 12 24 36 48 60 72
Time (hours)
Tat-R5M4 + Prostratin
Prostratin
Tat-R5M4
Control
J-Lat 6.3
Fold change over control
0 5 10 15
Tat-R5M4
Prostratin
Tat-R5M4 + Prostratin
B)
J-Lat 6.3
Fold change in GFP (HIV reactivation)
0 2 4 6 8
0 12 24 36 48 60 72
Time (hours)
Tat-R5M4 + Romidepsin
Romidepsin
Tat-R5M4
Control
J-Lat 6.3
Fold change over control
0 2 4 6
Tat-R5M4
Romidepsin
Tat-R5M4 + Romidepsin
C)
J-Lat 10.6
Fold change in GFP (HIV reactivation)
0 10 20 30
0 12 24 36 48 60 72
Time (hours)
Tat-R5M4 + Prostratin
Prostratin
Tat-R5M4
Control
J-Lat 10.6
Fold change over control
0 5 10 15 20
Tat-R5M4
Prostratin
Tat-R5M4 + Prostratin
D)
J-Lat 10.6
Fold change in GFP (HIV reactivation)
0 5 10 15
0 12 24 36 48 60 72
Time (hours)
Tat-R5M4 + Romidepsin
Romidepsin
Tat-R5M4
Control
J-Lat 10.6
Fold change over control
0 2 4 6
Tat-R5M4
Romidepsin
Tat-R5M4 + Romidepsin
E)
J-Lat 9.2
Fold change in GFP (HIV reactivation)
0 5 10 15
0 12 24 36 48 60 72
Time (hours)
Tat-R5M4 + Prostratin
Prostratin
Tat-R5M4
Control
J-Lat 9.2
Fold change over control
0 5 10 15
Tat-R5M4
Prostratin
Tat-R5M4 + Prostratin
F)
J-Lat 9.2
Fold change in GFP (HIV reactivation)
0 1 2 3 4 5
0 12 24 36 48 60 72
Time (hours)
Tat-R5M4 + Romidepsin
Romidepsin
Tat-R5M4
Control
J-Lat 9.2
Fold change over control
0 2 4 6
Tat-R5M4
Romidepsin
Tat-R5M4 + Romidepsin
G)
J-Lat 8.4
Fold change in GFP (HIV reactivation)
0 5 10 15
0 12 24 36 48 60 72
Time (hours)
Tat-R5M4 + Prostratin
Prostratin
Tat-R5M4
Control
J-Lat 8.4
Fold change over control
0 5 10 15
Tat-R5M4
Prostratin
Tat-R5M4 + Prostratin
H)
J-Lat 8.4
Fold change in GFP (HIV reactivation)
0 1 2 3 4
0 12 24 36 48 60 72
Time (hours)
Tat-R5M4 + Romidepsin
Romidepsin
Tat-R5M4
Control
J-Lat 8.4
Fold change over control
0 2 4 6
Tat-R5M4
Romidepsin
Tat-R5M4 + Romidepsin
I)
JLat-15.4
Fold change in GFP (HIV reactivation)
1 2 3 4
0 12 24 36 48 60 72
Time (hours)
Tat-R5M4 + Prostratin
Prostratin
Tat-R5M4
Control
J-Lat 15.4
Fold change over control
0 2 4 6
Tat-R5M4
Prostratin
Tat-R5M4 + Prostratin
J)
J-Lat 15.4
Fold change in GFP (HIV reactivation)
0 2 4 6
0 12 24 36 48 60 72
Time (hours)
Tat-R5M4 + Romidepsin
Romidepsin
Tat-R5M4
Control
J-Lat 15.4
Fold change over control
0 2 4 6
Tat-R5M4
Romidepsin
Tat-R5M4 + Romidepsin
K)
Tat mRNA + Prostratin
6.3
10.6
8.4
9.2
15.4
0 5 10 15 20
L)
Tat mRNA + Romidepsin
6.3
10.6
8.4
9.2
15.4
0 1 2 3 4 5 6

**Figure S2: Increase in latency reversal among J-Lat clones during co-administration of Tat-mRNA and small molecule LRAs.** J-Lat clones were treated with either prostratin (5 µM), romidepsin (0.1 µM), suboptimal levels of Tat.R5M4 mRNA-LNP (100 ng), or indicated combinations. **A-J)** Line graphs (left) depict the longitudinal fold change in GFP reporter signal, normalized to time zero, over 72 hours using the Incucyte SX5. Bar graphs (right) depict the cumulative fold change calculated as the area-under-the-curve of the longitudinal fold change in the associated line graph. Dotted horizontal lines on bar graphs represent the no treatment control. Error bars represent SEM +/- of technical triplicates. **K-L)** Radar plots show the cumulative fold change in GFP signal as derived from bar graphs (A-J) of each individual treatment condition and combination for all 5 J-Lat clones.

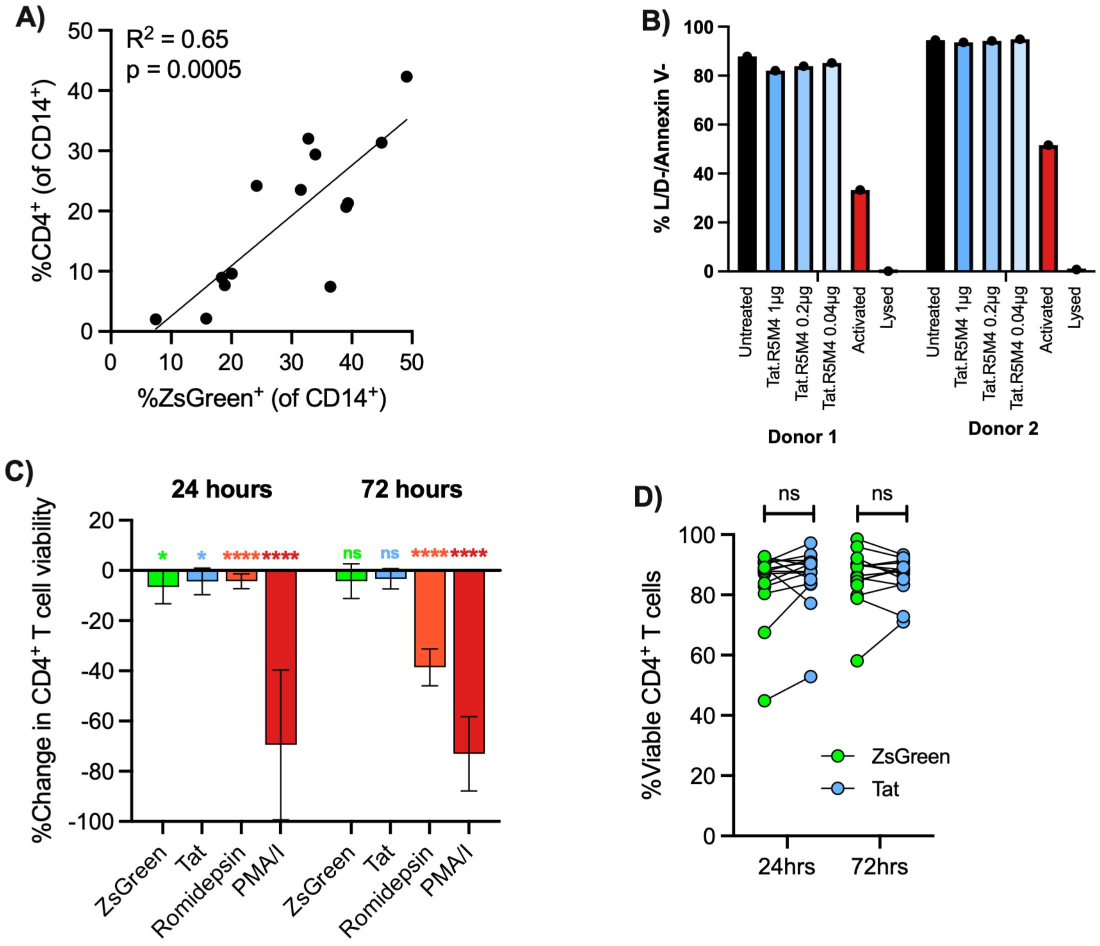

**Figure S3: Transfection efficiency and viability of primary cells treated with Ib-Tat mRNA-LNP. A)** Linear regression of the frequency of $CD14^+$ monocytes expressing CD4 and the frequency of $ZsGreen^+$ $CD14^+$ monocytes after treatment with Ib-ZsGreen mRNA-LNP. **B)** $CD4^+$ T cells from two donors were treated with a range of Ib-Tat mRNA-LNP doses and assessed using staining with both Live/Dead Aqua and Annexin V. Frequency of viable cells (defined as viability dye negative and Annexin V negative) as measured by flow cytometry after cells were activated with PMA/I, lysed, left untreated, or treated with Ib-Tat mRNA-LNP. Left and right bars show data from two donors. **C)** Change in viability (defined as blue viability dye negative) measured across multiple donors comparing treatment with targeted mRNA-LNP interventions and romidepsin or PMA/Ionomycin. Asterisks indicate a significant change in the frequency of viable cells compared to untreated controls at 24 hours (left) and 72 hours (right) post treatment among n=14 PBMC donors. Statistics generated from a two-tailed unpaired t-test ($*p < 0.05$, $**p < 0.01$, $***p < 0.001$, $****p < 0.0001$). **D)** Unpaired t-test comparing the frequency of viable cells between Tat mRNA-LNP and ZsGreen mRNA-LNP treated PBMCs at 24 (left) and 72 (right) hours.

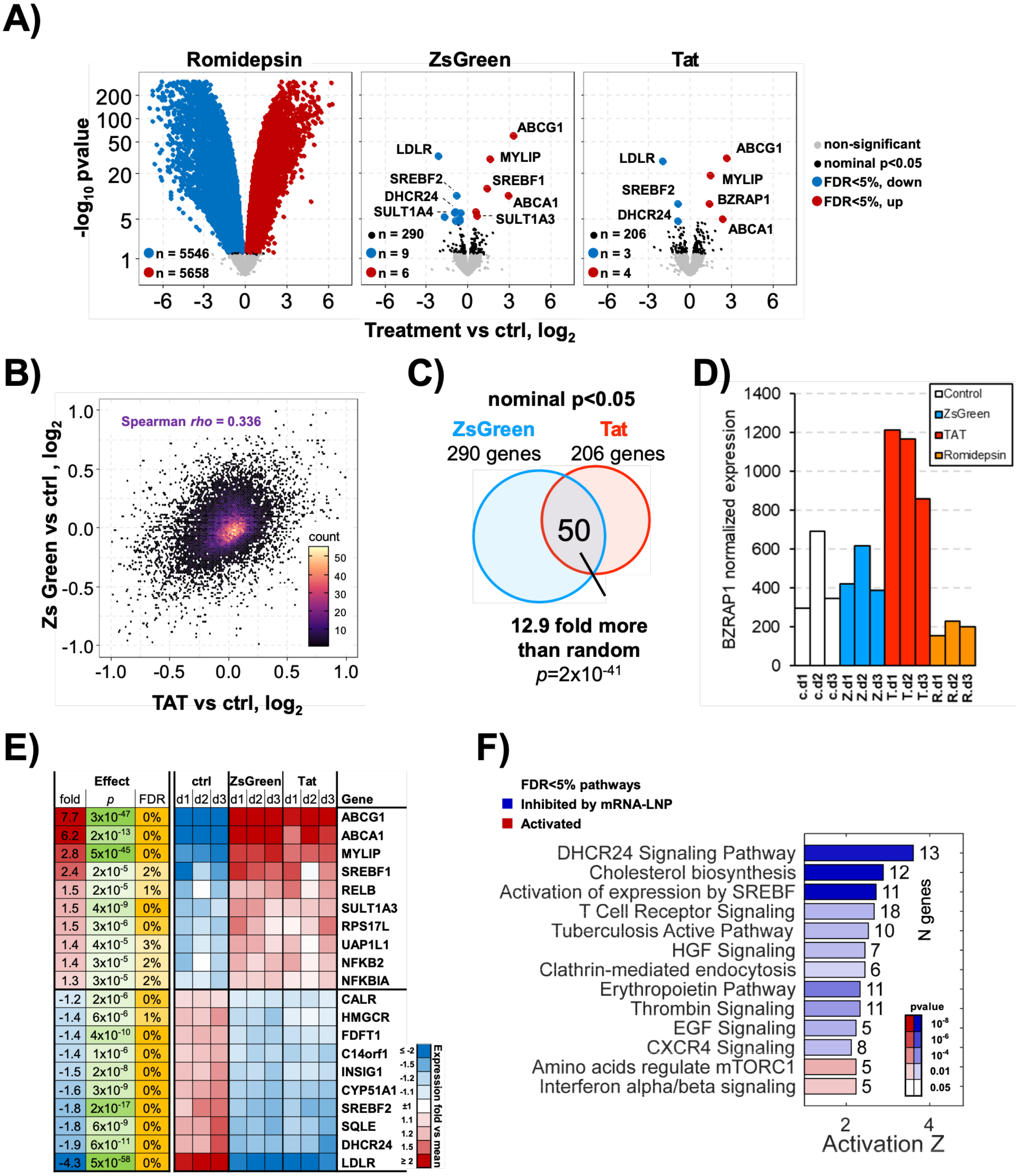

| Effect | | | ctrl | | | ZsGreen | | | Tat | | | |
|---|---|---|---|---|---|---|---|---|---|---|---|---|
| fold | $p$ | FDR | d1 | d2 | d3 | d1 | d2 | d3 | d1 | d2 | d3 | **Gene** |
| 7.7 | $3x10^{-47}$ | 0% | | | | | | | | | | **ABCG1** |
| 6.2 | $2x10^{-13}$ | 0% | | | | | | | | | | **ABCA1** |
| 2.8 | $5x10^{-45}$ | 0% | | | | | | | | | | **MYLIP** |
| 2.4 | $2x10^{-5}$ | 2% | | | | | | | | | | **SREBF1** |
| 1.5 | $2x10^{-5}$ | 1% | | | | | | | | | | **RELB** |
| 1.5 | $4x10^{-9}$ | 0% | | | | | | | | | | **SULT1A3** |
| 1.5 | $3x10^{-6}$ | 0% | | | | | | | | | | **RPS17L** |
| 1.4 | $4x10^{-5}$ | 3% | | | | | | | | | | **UAP1L1** |
| 1.4 | $3x10^{-5}$ | 2% | | | | | | | | | | **NFKB2** |
| 1.3 | $3x10^{-5}$ | 2% | | | | | | | | | | **NFKBIA** |
| -1.2 | $2x10^{-6}$ | 0% | | | | | | | | | | **CALR** |
| -1.4 | $6x10^{-6}$ | 1% | | | | | | | | | | **HMGCR** |
| -1.4 | $4x10^{-10}$ | 0% | | | | | | | | | | **FDFT1** |
| -1.4 | $1x10^{-6}$ | 0% | | | | | | | | | | **C14orf1** |
| -1.5 | $2x10^{-8}$ | 0% | | | | | | | | | | **INSIG1** |
| -1.6 | $3x10^{-9}$ | 0% | | | | | | | | | | **CYP51A1** |
| -1.8 | $2x10^{-17}$ | 0% | | | | | | | | | | **SREBF2** |
| -1.8 | $6x10^{-9}$ | 0% | | | | | | | | | | **SQLE** |
| -1.9 | $6x10^{-11}$ | 0% | | | | | | | | | | **DHCR24** |
| -4.3 | $5x10^{-58}$ | 0% | | | | | | | | | | **LDLR** |

**Figure S4: Bulk RNAseq analysis of transcriptome differences in human CD4$^+$ T cells treated with Ib-Tat mRNA-LNP.** CD4$^+$ T cells from 3 people without HIV were treated in technical duplicate with either CD4-targeted Tat mRNA-LNP, CD4-targeted ZsGreen mRNA-LNP, Romidepsin, or left untreated. Cells were harvested at 24-hours post treatment for RNA extraction and bulk RNAseq. **A)** Volcano plot of effects for Romidepsin, Ib-ZsGreen mRNA-LNP, and Ib-Tat mRNA-LNP compared to untreated controls shown on the same scale for direct comparison. Genes with nominal $p<0.05$ are shown as black dots and FDR<5% genes are colored by direction of change. **B)** Strong similarity of Tat and ZsGreen effects visualized as a hexagonal binning plot with Spearman coefficient correlation highlighted. **C)** Significance of overlap between Ib-ZsGreen and Ib-Tat mRNA-LNP treatment effects shown by Venn diagram depicting the numbers of commonly differentially expressed genes with respect to untreated controls that are shared between treatment types at 24-hours post treatment. **D)** Expression of the only gene with significant unique effect (FDR<5%) of Ib-Tat vs Ib-ZsGreen mRNA-LNP treatment. **E)** Heat map showing the full list of coding genes with significant effect in combined comparison model of Tat and ZsGreen vs untreated control. Red and blue columns represent individual donors with shades indicating magnitude of upregulation/downregulation, respectively, compared to average across treatments. The far-left column represents the average fold-change in gene expression across donors between Ib-Tat and Ib-ZsGreen mRNA-LNP treated samples compared to all untreated controls, its nominal p-value and False Discovery Rate (FDR). **F)** Ingenuity Pathway Analysis (IPA) of genes with shared significant effect ($p<0.05$) between Ib-Tat mRNA-LNP and Ib-ZsGreen mRNA-LNP treatments. The figure shows pathways significantly enriched (FDR<5%) and predicted by IPA to be activated (red) or inhibited (blue) (activation Z-score of at least 2) based on direction of change for genes from the pathway.

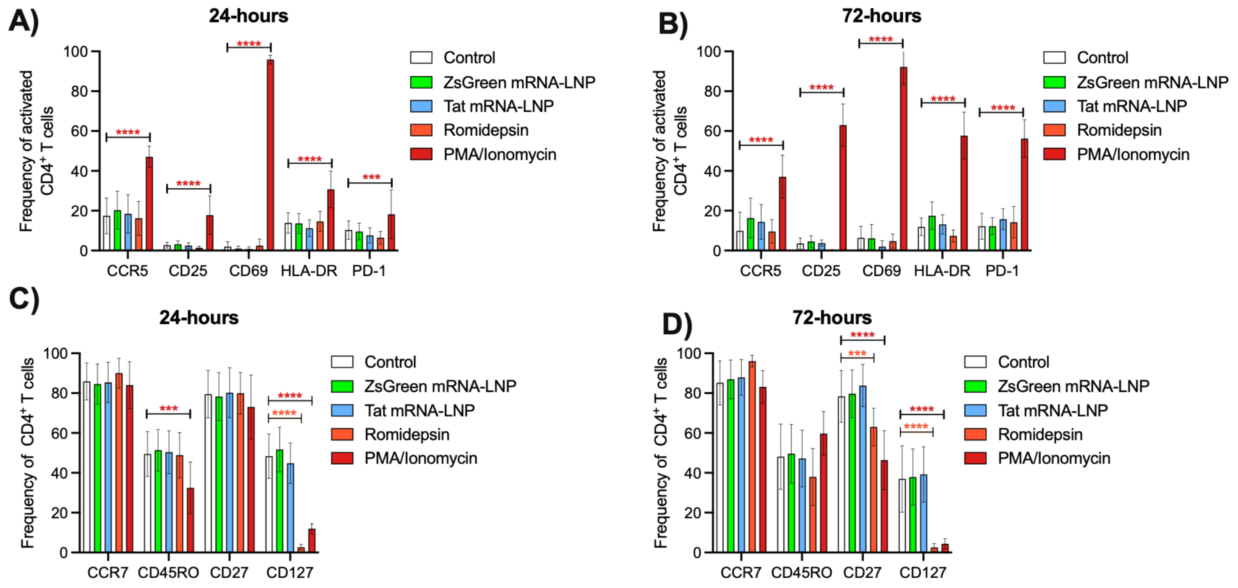

**Figure S5: Activation and memory phenotype profiling after LNP treatment.** PBMCs from 14 donors were plated in technical duplicate and treated with Ib-Tat or Ib-ZsGreen mRNA-LNP, romidepsin, PMA/Ionomycin, or maintained as untreated controls. Cells were analyzed 24-hours and 72-hours post treatment via multi-parameter flow cytometry for viability, mRNA transfection, and markers of cellular activation and memory T cell profiles. **(A-D)** The bars depict the average frequency of the indicated activation (A-B) or memory (C-D) marker at 24-hours (A, C) or 72-hours (B, D) post-treatment in total $CD4^+$ T cells. Each donor and experimental condition was performed in technical duplicate and averaged. Error bars represent ±SD. Statistics are derived from the Tukey-Kramer test (*$p < 0.05$, **$p < 0.01$, ***$p < 0.001$, ****$p < 0.0001$).

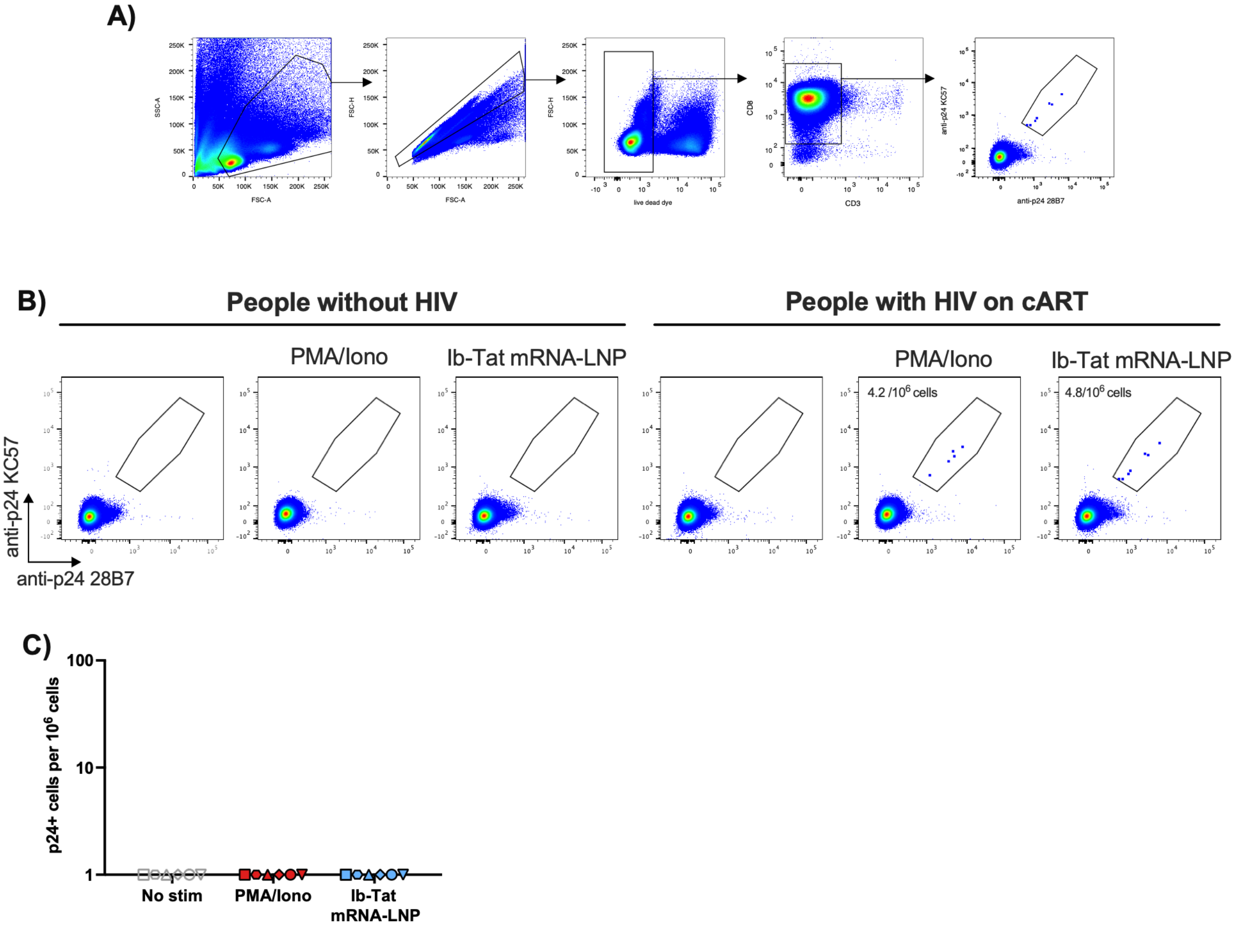

**Figure S6: Gating strategy and controls for *ex vivo* reactivation of intracellular p24. A)** Flow cytometry gating scheme to identify T cells staining double positive for two distinct antibody clones recognizing p24. **B)** Representative flow plots show the frequency of p24$^{++}$ cells in people without HIV (left) and PWH (right) after no treatment, treatment with PMA/I or Ib-Tat mRNA-LNP. **C)** Frequency of p24+ cells identified following treatment of cells from people without HIV.

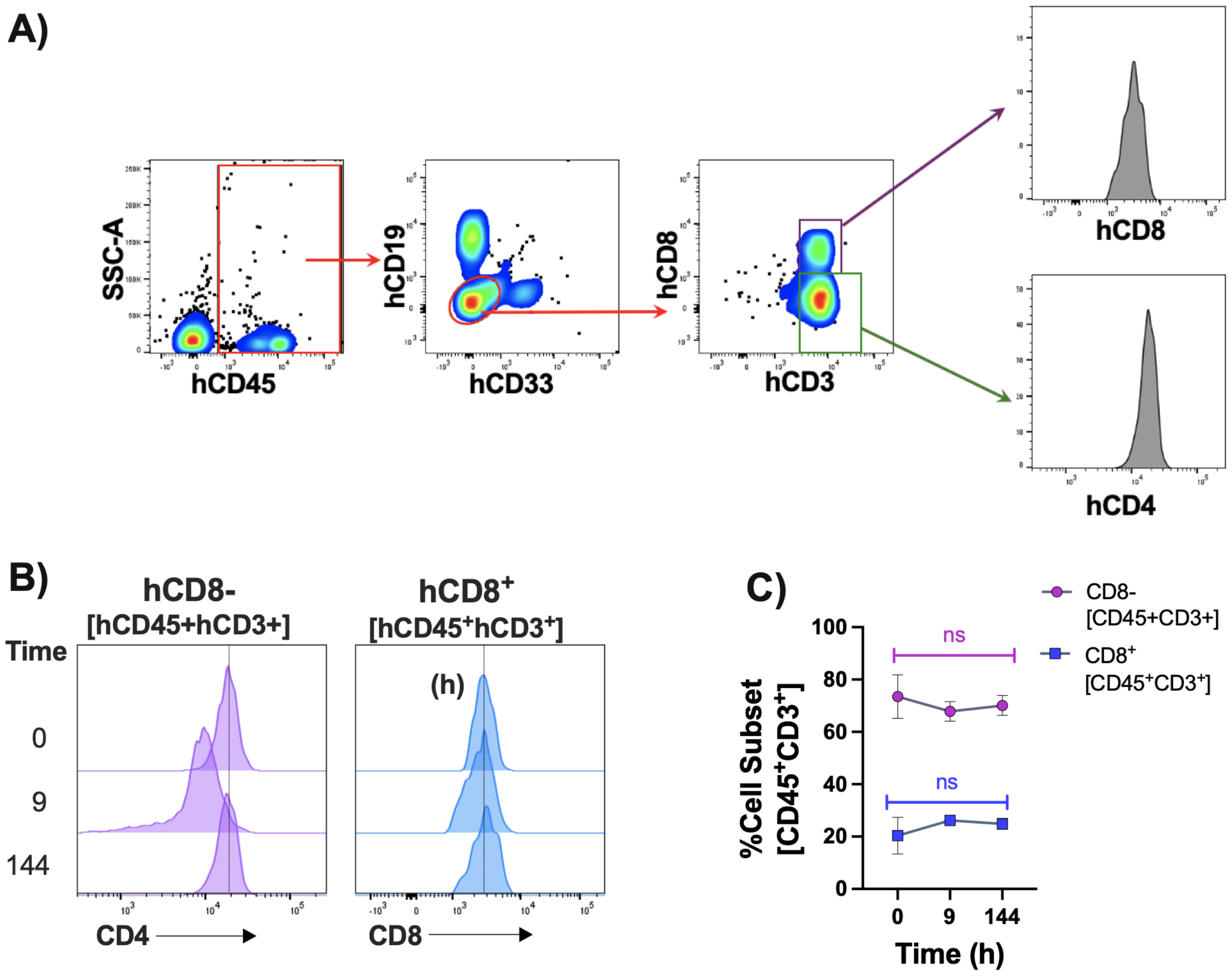

**Figure S7: Gating strategy and CD4 downregulation in Ib-Luc mRNA-LNP treated humanized mice (hu-mice). A)** Gating strategy for values reported in Fig. 4, S7, and S8. **B)** Representative flow cytometry histograms showing surface CD4 and CD8 expression on $CD8^-$ and $CD8^+$ T cells, left and right respectively, in peripheral blood at the indicated time points. **C)** Frequencies of T cell populations in peripheral blood at the indicated time points. Each data point represents mean values of two mice. (**$P < 0.01$; ***$P < 0.001$; ns, not significant; two-way ANOVA with Sidak’s multiple comparison test).

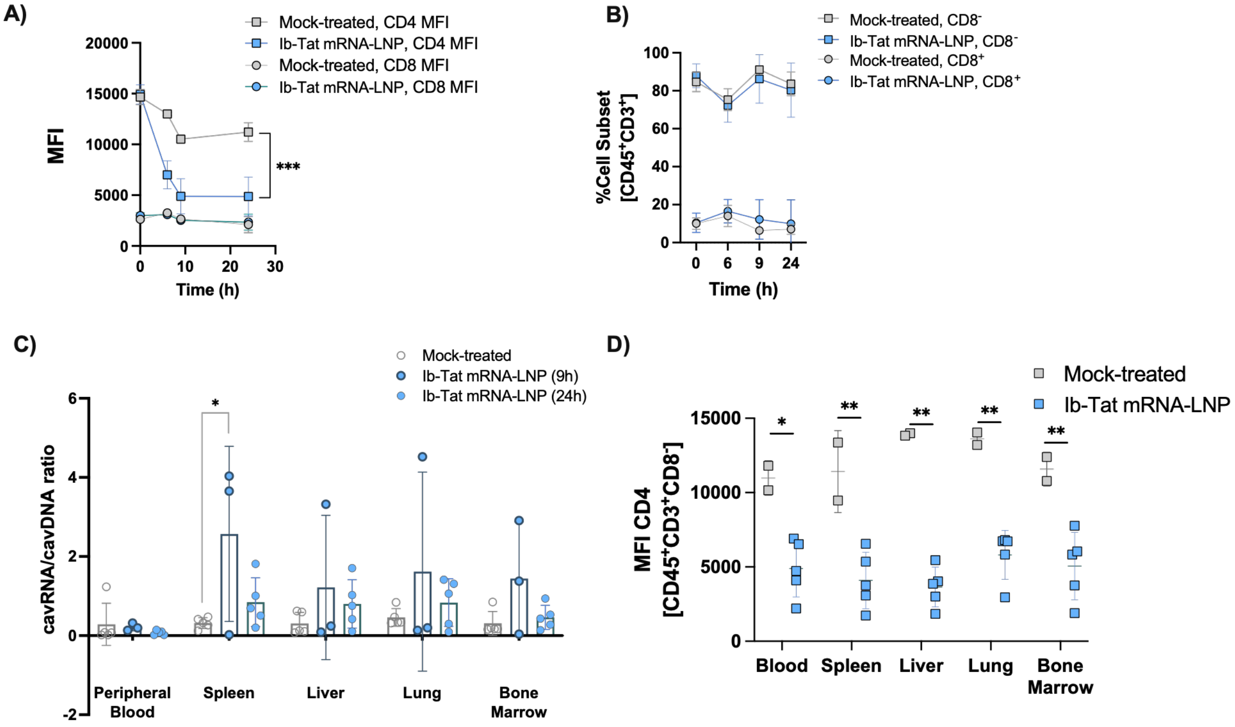

**Figure S8: CD4 fluorescence, T cell populations, and cavRNA/cavDNA ratios in hu-mice blood and tissues following Ib-Tat mRNA-LNP infusion**. **A-B)** Average mean fluorescence intensity (MFI, A) and frequencies (D) for CD4- and CD8-expressing cells gated as $CD45^+CD3^+CD8^-$ and $CD45^+CD3^+CD8^+$ in peripheral blood at indicated time points post administration. Cell populations were identified using the gating strategy in Figure S7. Data points represent mean ± SD for 2–5 mice per time point. **C)** Ratios of cell-associated RNA (caRNA) to proviral DNA (vDNA) measured by qRT-PCR in tissues collected at the indicated time points. ($*p < 0.05$; one-way ANOVA with Tukey's multiple comparisons test). **D)** CD4 MFI on $CD45^+CD3^+CD8^-$ cells in tissues at 24h post-administration. Each data point represents one mouse; mean ± SD is indicated. $*p < 0.05$; $**P < 0.01$; $***P < 0.001$; two-way ANOVA with Sidak’s multiple comparisons test.

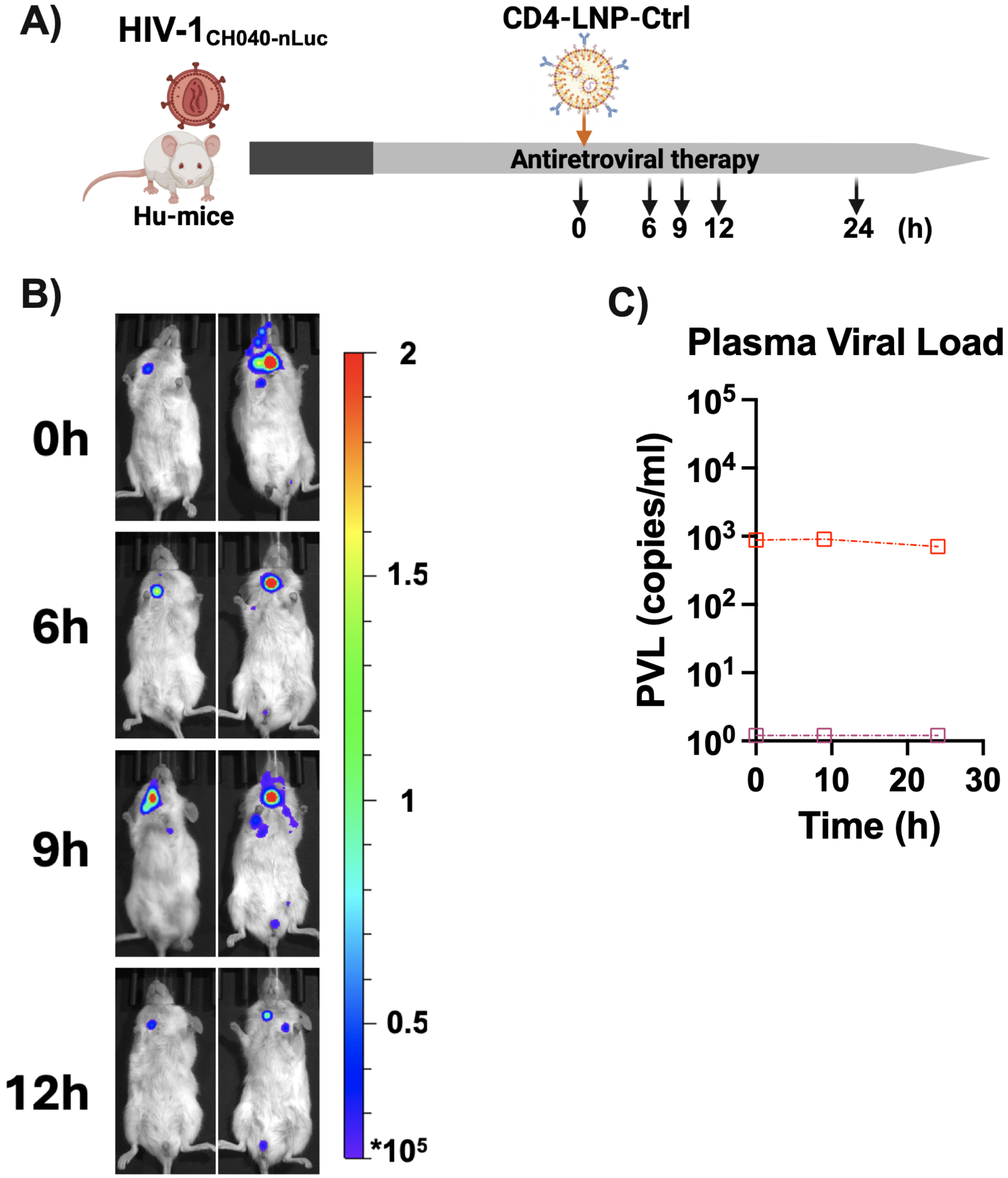

**Figure S9: Control CD4-LNP do not induce HIV-1 transcription**. **A)** Experimental outline. Hu-mice were infected with HIV-$1_{CH040-nLuc}$ and maintained on cART for viral suppression. After 4 weeks, mice received control CD4-LNP (10 µg per mouse) and were subsequently monitored longitudinally by bioluminescence imaging and peripheral blood sampling. **B)** Bioluminescence images of two mice at the indicated times post-administration in ventral position. Vertical panels represent serial imaging of the same mouse, whereas images aligned horizontally represent the two mice imaged at the same time point. Scale bars in (B) denote radiance (photons/s/$cm^2$/steradian). **C)** Plasma viral load (pVL) measured by qRT-PCR at the indicated time points post administration. Each line represents one mouse.

**A)**

| ANIMAL ID | Time point | Intact GAG+ENV+ | gag (FAM+) only | Env (HEX+) only | Total positive | 2 LTR | IPDA/per Million CD4 | DNA Shearing |
|---|---|---|---|---|---|---|---|---|
| | | | | | | **circles** | **excluding 2LTR circles** | **Index** |
| 36827 | 2/7/24 | 17 | 35 | 17 | 69 | 17 | 0 | 0.14 |
| 36826 | 2/7/24 | 93 | 348 | 0 | 442 | 13 | 81 | 0.23 |
| 36848 | 2/7/24 | 37 | 35 | 73 | 146 | 0 | 37 | 0.43 |
| DI 48 | 2/7/24 | 157 | 479 | 39 | 675 | 15 | 143 | 0.26 |
| BO24 | 2/7/24 | 221 | 182 | 37 | 440 | 75 | 145 | 0.18 |
| DG56 | 2/7/24 | 477 | 147 | 129 | 752 | 0 | 477 | 0.24 |
| CX51 | 2/7/24 | 0 | 38 | 0 | 38 | 0 | 0 | 0.24 |
| CX55 | 2/7/24 | 531 | 437 | 54 | 1022 | 242 | 288 | 0.23 |
| DG59 | 2/7/24 | 18 | 18 | 36 | 71 | 18 | 0 | 0.16 |
| 36827 | 6/6/24 | 37 | 61 | 122 | 220 | 6 | 30 | 0.08 |
| 36826 | 6/6/24 | 121 | 75 | 98 | 295 | 6 | 115 | 0.07 |
| 36848 | 6/6/24 | 22 | 29 | 29 | 80 | 0 | 22 | 0.12 |
| DI 48 | 6/6/24 | 90 | 53 | 81 | 225 | 5 | 85 | 0.08 |
| BO24 | 6/6/24 | 78 | 39 | 84 | 201 | 0 | 78 | 0.09 |
| DG56 | 6/6/24 | 141 | 185 | 82 | 408 | 39 | 103 | 0.06 |
| 36827 | 7/22/24 | 13 | 25 | 26 | 64 | 0 | 13 | 0.12 |
| 36826 | 7/22/24 | 31 | 0 | 21 | 52 | 5 | 26 | 0.05 |
| 36848 | 7/22/24 | 11 | 20 | 20 | 51 | 0 | 11 | 0.16 |
| CX51 | 7/22/24 | 69 | 121 | 138 | 329 | 35 | 34 | 0.23 |
| CX55 | 7/22/24 | 254 | 81 | 150 | 484 | 77 | 177 | 0.18 |
| DG59 | 7/22/24 | 5 | 10 | 35 | 51 | 0 | 5 | 0.10 |

**B)**

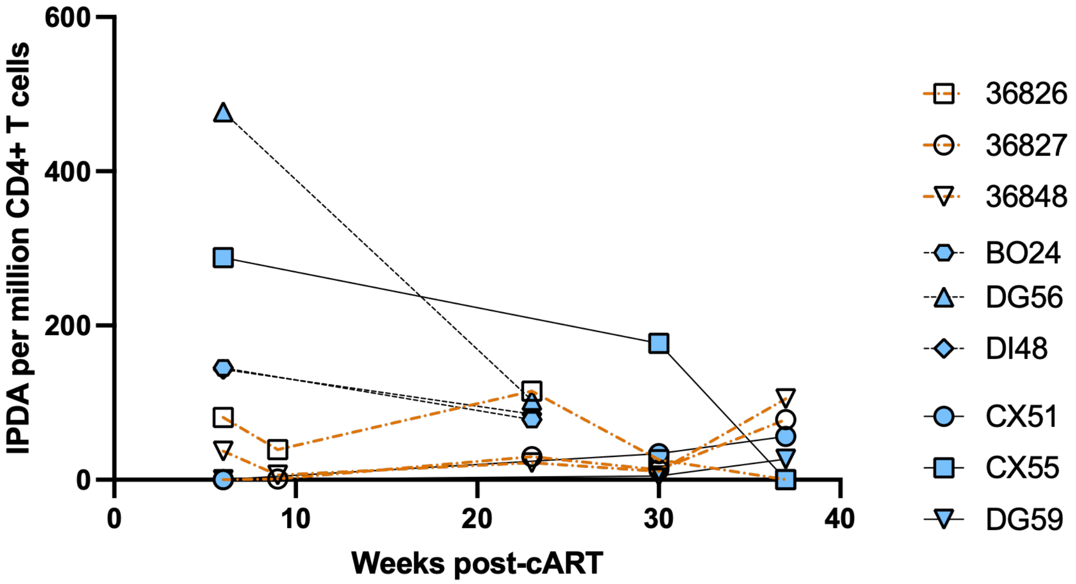

**Figure S10: IPDA values for SHIV-infected rhesus macaques. A)** Table showing the intact proviral DNA copies, 2LTR circles per million of isolated $CD4^+$ T cells from PBMC and the DNA shearing index of the samples assessed. **B)** Longitudinal Intact proviral DNA copies per million of isolated $CD4^+$ T cells from PBMC values plotted for each macaque.

| ID | Sex | DOB | Group | Date of Infusion | Weight at Infusion (kg) |
| --- | --- | --- | --- | --- | --- |
| CX51 | F | 1/26/20 | 1mg/kg | 8/26/24 | 5.5 |
| CX55 | F | 2/10/20 | 1mg/kg | 8/26/24 | 6.2 |
| DG59 | M | 8/27/19 | 1mg/kg | 8/26/24 | 6.2 |
| BO24 | M | 5/22/19 | 0.3mg/kg | 5/21/24 | 7.9 |
| DG56 | M | 7/2/19 | 0.3mg/kg | 5/21/24 | 8.1 |
| DI48 | M | 7/17/20 | 0.3mg/kg | 5/21/24 | 6.5 |
| 36826 | F | 5/16/17 | Control | 8/26/24 | 5.9 |
| 36827 | F | 6/16/17 | Control | 8/26/24 | 4.8 |
| 36848 | F | 6/17/17 | Control | 8/26/24 | 4.9 |

**Table S1: NHP Demographic data.** Demographic data of nine rhesus macaques used in this study.

**Data S1: Laboratory values collected at key timepoints in NHPs.** Longitudinal monitoring of complete blood count and blood chemistry values is summarized. Data are organized longitudinally for each macaque with group indicated in Column A. Date of receipt of the indicated infusion is highlighted in red font. Laboratory values that fall outside of reference ranges are indicated with orange fill.
